# Beached plastics as reservoirs of cultivable fungal diversity: from high-throughput culturomics to functional screening

**DOI:** 10.64898/2026.12.15.773496

**Authors:** Juliette Illien, Alfredo de La Moneda, Tom Rainbow, Emmanuel Coton, Gaëtan Burgaud

## Abstract

Plastic-associated microbial communities harbour diverse fungi whose ecological roles and functional potential remain poorly characterized. Here, we investigated the cultivable fungal diversity associated with beached plastics and screened selected isolates for growth in polymer-containing media. Fifty-seven plastic items comprising fragments, films and fibres were collected from two coastal sites in Tenerife, Spain. Surface-associated microorganisms were subjected to high-throughput cultivation, using laser nephelometry, under 84 conditions combining six polymers (LDPE, PET, PS, PVC, PHBV and PCL) or polymer-free controls, glucose supplementation, sea salt supplementation and inoculum dilutions. Fungal growth was detected in 166 wells originating from 24 plastic items, finally yielding 180 purified isolates. MSP-PCR-based dereplication and multi-marker sequencing of representative isolates assigned the collection to 36 taxa belonging to 17 genera. Ascomycota dominated the recovered taxon richness, with *Cladosporium* accounting for 61.7% (n=111 isolates). Nine representative isolates were subsequently analyzed by laser nephelometry, revealing growth responses in polymer-containing media for seven isolates under at least one of the tested conditions. *Hortaea werneckii* displayed the broadest response profile, whereas an isolate assigned to *Cladosporium* produced the highest modelled maximum signal. Interestingly, more isolates showed growth under marine-like conditions, with sea salt supplementation, than without added sea salts. These findings established beached plastics as reservoirs of cultivable fungal diversity and identify candidates for further functional investigation.

**Highlights:**

- A culturomics-based approach applied to 57 beached plastics yielded 180 fungal isolates
- Ascomycota dominated the collection, with a predominance of dematiaceous fungi
- Seven isolates showed growth in polymer-containing media
- Growth profiles varied with sea salt supplementation.

## Introduction

Plastic materials that reach natural environments are rapidly colonized by microorganisms, leading to the formation of complex biofilm-associated communities collectively referred to as the plastisphere (Zettler et al., 2013). Over the last decade, plastisphere research has revealed that plastic surfaces constitute distinct ecological niches hosting microbial assemblages that often differ from those found in the surrounding environment (Amaral-Zettler et al., 2020; Wright et al., 2020). Plastic-associated microbial communities have now been documented in a wide range of ecosystems, including soils, freshwater and marine environments, from tropical ecosystems to polar regions, highlighting the plastisphere as a globally distributed microbial habitat with potential implications for nutrient cycling, species dispersal and pollutant transformation (Ormsby & Quilliam, 2026). Despite the rapid expansion of plastisphere research, current knowledge remains largely derived from culture-independent approaches. Amplicon-based metabarcoding, metagenomics, metatranscriptomics and integrated multi-omics approaches have considerably improved our understanding of the taxonomic composition and functional potential of plastic-associated microbial communities (Eyheraguibel et al., 2025; Lips et al., 2026; Philip et al., 2024). However, plastisphere research has historically been dominated by bacterial studies, despite increasing evidence that eukaryotic microorganisms also constitute integral components of plastic-associated biofilms (M. Kettner et al., 2019). In particular, fungi are now recognized as widespread inhabitants of the plastisphere and may play important ecological roles owing to their capacity to colonize surfaces and establish biofilms (Peng et al., 2024). Recent metabarcoding surveys conducted across marine, freshwater and terrestrial ecosystems have revealed diverse fungal assemblages associated with plastic debris and suggest that their distribution is shaped by environmental conditions and substrate characteristics (Philippe et al., 2023; Xue et al., 2021). Yet, our understanding of the fungal plastisphere remains largely based on environmental DNA surveys, with comparatively few studies providing access to cultivable isolates suitable for ecological and functional investigations.

Plastic-associated fungi represent particularly promising organisms from both ecological and functional perspectives. Indeed, as major decomposers in natural ecosystems, they possess remarkable metabolic versatility and are capable of exploiting a wide range of complex organic substrates (Pathak & Navneet, 2017). Their filamentous or unicellular growth forms, capacity to colonize hydrophobic surfaces, and production of extracellular enzymes facilitate biofilm establishment and interactions with polymeric materials (Ekanayaka et al., 2022). Moreover, numerous fungal taxa have been reported to alter or degrade synthetic polymers under laboratory conditions, including polyethylene (PE), polyurethane (PU), polyethylene terephthalate (PET) and polycaprolactone (PCL), highlighting their potential contribution to plastic weathering and biodegradation processes (Temporiti et al., 2022; Urbanek et al., 2018; Zeghal et al., 2021).

Beached plastic debris has emerged as a particularly valuable reservoir of fungal diversity. Recent studies have reported the dominance of filamentous Ascomycota, with genera such as *Aspergillus*, *Penicillium*, *Cladosporium*, *Fusarium*, *Paecilomyces* and *Pestalotiopsis* frequently detected across geographically distant coastal environments (Chaimusik et al., 2024; Dąbrowska et al., 2026; Rakhmawati et al., 2025). Many of these taxa are recognized for their broad metabolic capabilities and their capacity to produce extracellular enzymes involved in the degradation of complex organic substrates, including laccases, peroxidases, cutinases, and lipases (Safdar et al., 2024; Zeghal et al., 2021; Zhai et al., 2023). Importantly, several species within these genera have been shown to alter or degrade synthetic polymers (Harrat et al., 2026). Notable examples include marine fungi such as *Zalerion maritima* (Paço et al., 2017) and *Alternaria alternata* (Gao et al., 2022), as well as several species belonging to the genus *Aspergillus*, which have demonstrated the capacity to degrade a broad range of synthetic polymers including PE (Restrepo-Flórez et al., 2014), PET (Kawai et al., 2019), PVC (Ali et al., 2014) and PS (Umamaheswari & Murali, 2013). Consequently, beached plastics are increasingly regarded not only as vectors of fungal dispersal but also as reservoirs of microorganisms potentially involved in plastic transformation and biodegradation processes.

Despite these advances, knowledge of the cultivable diversity and functional potential of fungi associated with beached plastics remains limited, particularly in coastal regions heavily impacted by anthropogenic activities. The Canary Islands represent a relevant study system in this context. The archipelago lies in the path of the Canary Current, which delivers floating plastic debris from remote sources to its shores (García-Regalado et al., 2024; Herrera et al., 2018), while local pressures such as tourism (Rapp et al., 2020; Schreiber et al., 2025) may further contribute to the accumulation of diverse plastic debris. Yet, little is known about the cultivable fungal communities associated with beached plastics in this region and their potential relevance for plastic transformation processes. To address this knowledge gap, we investigated the cultivable fungal plastisphere associated with beached plastic debris collected along the coastline of Tenerife (Canary Islands, Spain) using a high-throughput culturomics approach coupled with multi-marker molecular identification and laser nephelometry screening. Specifically, our objectives were to (i) assess the taxonomic diversity of cultivable fungi associated with different categories of beached plastic litter and (ii) characterize the growth responses of selected isolates in media containing plastic polymers as the only added carbon source, with and without sea salt supplementation, to identify candidates for subsequent investigation of polymer utilization and biodegradation.

## Materials and methods

### Sampling and characterization of beached plastic debris

In October 2025, a total of 57 beached plastic items were collected from two coastal sites on the island of Tenerife, Spain: Playa de Alcalá (28.19969, -16.82787) and Playa San Juan (28.179734, -16.812515). For each item, metadata including sampling location, plastic morphology (fragment, fibre, or film), estimated size class (macro-, meso-, or microplastic), and colour were recorded. Size categories were defined as microplastics (<5 mm), mesoplastics (5–25 mm), and macroplastics (>25 mm). Polymer composition was determined by Fourier-transform infrared spectroscopy (FTIR), using a JASCO IRT-5200 infrared microscope in transmission mode. Plastic particles were individually inserted into a diamond compression cell, before undergoing 10 scans at a 4 cm^-1^ resolution in the 700-4000 cm^-1^ range. Spectra were acquired using SpectraManagerCapture software and subsequently processed and interpreted for polymer identification using the Spectragryph software, with an internal database of 42 referred polymers. The FTIR spectra of the environmental plastic items are available in the GitLab repository at https://gitlab.com/beached_fungi/plast4h2.

### Recovery of plastic-associated fungal communities

Microorganisms associated with the different plastic samples were recovered from plastic subsamples with a standardized surface area of 1 cm², with the exception of fibres, for which surface-area standardization was not feasible. The subsamples were then placed in 5 mL of 0.22 µm-filtered Bushnell-Haas (BH) minimum medium, composed of magnesium sulfate (0.2 g.L^-1^), calcium chloride (0.02 g.L^-1^), monopotassium phosphate and dipotassium phosphate (1 g.L^-1^ each), ammonium nitrate (1 g.L^-1^), and iron chloride (0.05 g.L^-1^). Cells were detached from the plastic surface using three ultrasonic cycles (3 × 3 min) at 40 kHz followed by vortexing, and microbial suspensions were prepared as undiluted, tenfold- and hundredfold-diluted suspensions in 0.22 µm-filtered BH.

Fungal recovery in media containing different polymers was investigated in 96-well microplates. Each experimental well contained one polymer, except for polymer-free controls. The four fossil-based conventional polymers corresponded to polystyrene (PS) beads (900 µm size, Goodfellow Cambridge Limited, Huntingdon, UK, ST31-PD-000103), low-density polyethylene (LDPE) powder (300 µm size, Goodfellow, ET31-PD-000131), polyethylene terephthalate (PET) powder (300 µm size, semi-crystalline and copolymer, crystallinity > 40%, Goodfellow, ES306031), and unplasticized polyvinyl chloride (PVC) flakes (250 µm size, Goodfellow, CV316010). The fossil-based biodegradable polymer corresponded to polycaprolactone flakes (PCL) (Powdered Polysciences, Inc., Warrington, UK, 25090-100) and the bio-based biodegradable polymer corresponded to poly(3-hydroxybutyrate-co-3-hydroxyvalerate) (PHBV), containing 1% hydroxyvalerate, supplied as a powder (300 µm size, 490 kg/mol MW, Goodfellow, BV34-PD-000130).

Plastic particles were deposited at polymer-specific final concentrations in the wells (% w/v) to avoid premature saturation of the laser nephelometer signal, namely LDPE, 0.1%; PET, 0.05%; PVC, 0.1%; PHBV, 0.01%; PS, 0.8%; and PCL, 0.2%. The particles were then immobilized at the bottom of the wells by incubation at 85 °C for 4 h. Subsequently, each well was filled with 180 µL of 0.22 µm-filtered BH medium supplemented with antibiotics (penicillin G and streptomycin, at final concentrations of 90 U/mL and 0,09 mg/mL, respectively) to prevent bacterial growth, either with or without 0.1% glucose (Sigma-Aldrich, Saint-Quentin-Fallavier, France), and with or without 3% sea salts (Sigma-Aldrich, Saint-Quentin-Fallavier, France). Following UV treatment on filled plates for 40 min, 20 µL of the obtained microbial suspension were added to each well, giving a final volume of 200 µL.

Overall, the experimental design comprised seven substrate conditions (six polymers and a polymer-free control), two glucose conditions, two sea salt conditions and three inoculum dilutions, yielding 84 combinations per environmental plastic item. The microplates were incubated at 25 °C for 21 days, and microbial growth was monitored every 2–3 days using laser nephelometry (NEPHELOstar Plus, BMG Labtech, Ortenberg, Germany). Light-scattering signals were expressed in relative nephelometric units (RNU). Wells exhibiting signals above 300 kRNU were selected for fungal isolation and purification under cultivation conditions matching those of the corresponding positive well.

### Molecular dereplication and identification

DNA extraction from each isolate was carried out using the Mag-Bind Universal Pathogen DNA Kit, following the manufacturer’s instructions. DNA concentration and purity were assessed using a NanoDrop 1000 Spectrophotometer (Thermo Fisher Scientific, Montigny-le-Bretonneux, France).

Molecular dereplication of the isolates was carried out using microsatellite-primed PCR (MSP-PCR) with the M13 primer (5’-GAGGGTGGCGGTTCT-3’), as described in (Rédou et al., 2015). Isolates were grouped according to their MSP-PCR banding profiles using the Dice similarity coefficient and unweighted pair group method with arithmetic mean (UPGMA) clustering in BioNumerics. Clusters were delineated using a similarity threshold of 75 %, with minor adjustments (+/-5 %), following (Rédou et al., 2015). Representative isolates from each cluster were selected for sequencing of the ribosomal DNA internal transcribed spacer (ITS) region using the ITS5 and ITS4 primers. Depending on the determined genus, additional markers were used to refine taxonomic assignments (Supplementary Table S1.A). Identifications established for sequenced representatives were extended to associated isolates on the basis of MSP-PCR dereplication results (i.e. profile proximity).

PCR products for taxonomic markers were visualized by agarose gel electrophoresis and sequenced by Eurofins Genomics. Sequence reads were trimmed and assembled into consensus sequences using Geneious (version 2026.0). Taxonomic assignments were based on BLASTn comparisons against the NCBI nucleotide database, considering percentage sequence identity, query coverage and E-value. Assignments were evaluated across the sequenced markers, and isolates were retained at genus level when species-level identification could not be resolved confidently. Marker-specific primers, amplification conditions and sequence accession numbers are provided in Supplementary Table S1.A-C, and S2.

The complete inventory of fungal isolates, including representative isolates, associated isolates and their taxonomic assignments, is provided in Supplementary Table S3.

### Phylogenetic analysis

ITS consensus sequences were aligned using ClustalW in MEGA 12 (Kumar et al., 2024), and the alignment was inspected and manually adjusted. Poorly aligned regions were removed using Gblocks (Castresana, 2000). Complementary markers were used to refine taxonomic identification but were not included in the tree reconstruction. Phylogenetic trees were inferred in MEGA 12 using the maximum likelihood method under the Tamura-Nei nucleotide substitution model (Tamura and Nei, 1993). The final alignment comprised 36 nucleotide sequences and 992 aligned positions. Branch support was assessed using 500 bootstrap replicates

### Screening of fungal growth in polymer-containing media

A secondary high-throughput screening was performed to evaluate the ability of selected fungal isolates to grow in the presence of plastic polymers as the sole intentionally supplemented carbon source under controlled laboratory conditions.

Nine fungal isolates were initially selected from the culture collection to encompass a broad range of taxonomic diversity and growth profiles observed during the primary culturomics experiment. The selection primarily included isolates that consistently exhibited growth under carbon-limited conditions during the initial screening. One additional isolate, *Hortaea werneckii*, was included based on previous reports of plastic-degradation potential in this species.

Fungal inocula were prepared by transferring a single agar plug (8 mm diameter) from actively growing colonies into 5 mL of sterile Bushnell–Haas (BH) medium, followed by vigorous agitation (Rotolab, maximum speed, 10 s) to maximise spore detachment.The spore suspension was then diluted to tenfold to achieve a concentration of approximately 10^6^ spores/mL, following the methodology described by Philippe et al., 2024.

Prior to inoculation, 96-well microplates were treated with an anti-condensation solution (Bergqvist, 2024) to improve laser acquisition throughout the incubation period. Each well received 180 µL of 22 µm-filtered BH medium supplemented with antibiotics and either without added sea salts or with 3% sea salts. Six polymer substrates (LDPE, PET, PS, PVC, PHBV and PCL) were individually tested under both salinity conditions, resulting in twelve experimental conditions per isolate. Polymer preparation and concentrations were identical to those described above. Wells were then inoculated with 20 µL of the fungal suspension, yielding a final working volume of 200 µL per well. Each condition was performed in triplicate. Uninoculated polymer-containing controls and inoculated polymer-free controls were included.

Microplates were incubated at 25 °C for 21 days. Fungal growth was monitored every 2–3 days using laser nephelometry.

### Processing of nephelometric data and growth modelling

Individual replicates were considered positive when their corrected signal exceeded 300,000 relative nephelometric units (RNU; 300 kRNU), after baseline correction at t0 and subtraction of the corresponding baseline-corrected uninoculated control signal. Modified Gompertz models (Zwietering et al., 1990) were fitted separately to individual replicate curves, using observations from the beginning of the experiment up to a peak supported by neighbouring observations. Observations after this peak were excluded from model fitting. Model fits were accepted when R² > 0.80. Replicate concordance was assessed using pairwise Spearman correlations over the overlapping pre-peak observation period, requiring at least four paired observations and a correlation coefficient >0.80. All three replicates were retained when every pair met this criterion. When only one pair was concordant, the two corresponding replicates were retained and the third was excluded. Conditions with no concordant pair, or with an ambiguous pattern involving two concordant pairs, were not retained. At least two positive replicates with valid model fits were required for a condition to be accepted. For each retained replicate, the modelled maximum signal within the fitted observation interval, maximum rate of signal increase and lag time were extracted. Condition-level parameters were calculated as the arithmetic means of the retained individual estimates. Replicate-level estimates were displayed using boxplots with individual data points. Maximum signal and maximum rate of signal increase were expressed in kRNU and kRNU/day, respectively; lag time was expressed in days. These parameters describe nephelometric signal dynamics rather than a biomass-specific growth rate. Analyses were performed in R (version 2023.09). The R scripts and associated laser nephelometry data are available in the GitLab repository: (Tamura & Nei, 1993).

## Results

### Characterization of beached plastic debris

A total of 57 beached plastic items were collected from two coastal sites on Tenerife Island. The collection encompassed diverse morphologies and size classes (Figure 1A). Overall, plastic fragments dominated the collection, accounting for 41 items (71.9%), followed by films (10 items, 17.5%) and fibres (6 items, 10.5%). By size class, 28 items were categorized as macroplastics (49.1%), 19 as mesoplastics (33.3%), and 10 as microplastics (17.5%). The distributions by morphology and size class are shown in Figure 1B.

**Figure 1.**
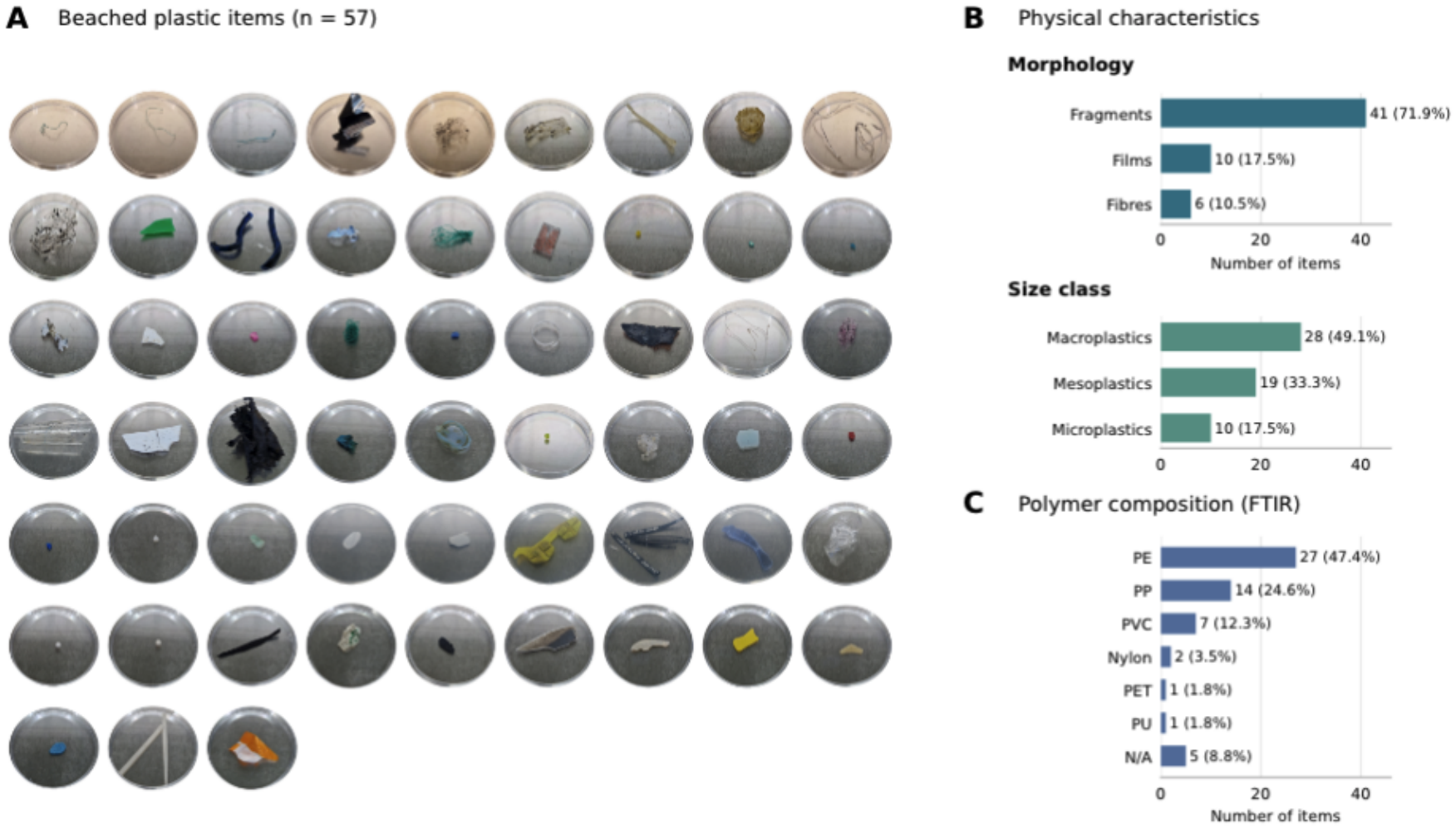
Photographic overview and physicochemical classification of the 57 beached plastic items investigated in this study. (A) Photographs of the 57 beached plastic items, numbered from 1 to 57 from left to right within each row, and from top to bottom across rows. (B) Distribution of the items by morphology and size class. (C) Polymer composition determined by Fourier-transform infrared (FTIR) spectroscopy. Bar-end labels in B and C indicate the number of items and the percentage of the total collection (n = 57). PE, polyethylene; PP, polypropylene; PVC, polyvinyl chloride; PET, polyethylene terephthalate; PU, polyurethane. N/A denotes items for which no specific polymer identity was assigned, including rubber-based materials.

FTIR analyses revealed that polyethylene (PE) was the predominant polymer, accounting for 27 items (47.4%), followed by polypropylene (PP), with 14 items (24.6%). The remaining identified polymers included polyvinyl chloride (PVC) (7 items, 12.3%), nylon (2 items, 3.5%), polyethylene terephthalate (PET) (1 item, 1.8%), and polyurethane (PU; 1 item, 1.8%). Five items (8.8%) remained unassigned to a specific polymer type (N/A), including rubber-based materials such as tyre wear particles. Overall, PE and PP together accounted for 41 of the 57 items (71.9%), highlighting the predominance of polyolefins in the sampled collection (Figure 1C).

### Patterns of fungal recovery across high-throughput cultivation conditions

A total of 4,956 individual culture assays were analyzed using the presented high-throughput culturomics workflow (see Materials and methods). Among these, 166 wells showed positive fungal growth (Figure 2A). Because several positive wells yielded multiple morphologically distinct isolates, a total of 180 purified fungal isolates were ultimately recovered.

**Figure 2.**
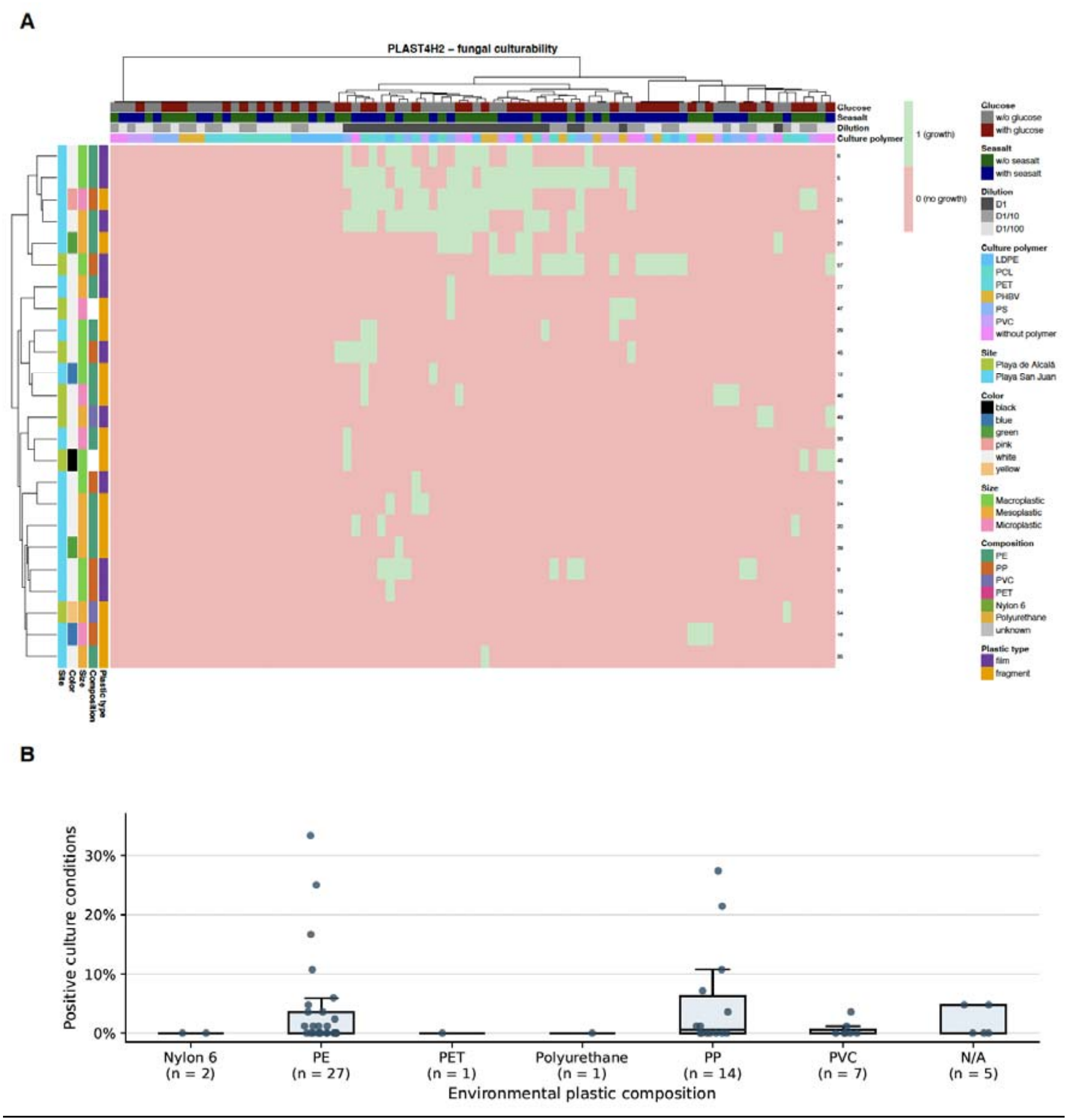
Patterns of fungal recovery across cultivation conditions and environmental plastic compositions. (A) Binary heatmap showing fungal growth across 84 cultivation conditions for the 24 plastic items yielding at least one positive culture. Rows correspond to individual plastic items, identified by their sample numbers, and columns correspond to cultivation conditions. Green and pink indicate growth and no growth, respectively. Dendrograms show hierarchical clustering of the binary growth profiles. Column annotations indicate glucose supplementation, sea salt supplementation, inoculum dilution and culture substrate. Row annotations indicate sampling site, colour, size class, environmental polymer composition and plastic morphology. The 33 items yielding no positive cultures are omitted from the heatmap. (B) Percentage of positive cultivation conditions for each of the 57 plastic items, grouped by environmental polymer composition. Each point represents one item; percentages were calculated as the number of positive conditions divided by 84, multiplied by 100. All individual observations are shown. Sample sizes are indicated below each category.

Cultivable fungi were recovered from 24 out of the 57 investigated plastic items (42.1%) under the experimental conditions tested. Macroplastics constituted the largest size category among items yielding fungal growth, accounting for 10 items (41.7% of the 24 positive items), and contributed 87 positive wells (52.4% of all positive wells). By environmental polymer composition, fungi were recovered from 13 PE items and 7 PP items, representing 54.2% and 29.2% of the positive items, respectively. These corresponded to recovery frequencies of 48.1% for PE (13/27) and 50.0% for PP (7/14). The proportion of positive culture conditions varied markedly among individual items (Figure 2B).

Fungal recovery differed among combinations of glucose and sea salt supplementation (Figure 2A). The highest number of positive wells was obtained in media supplemented with both sea salt and glucose, with 54 positive wells (32.5% of all positive wells). Media containing glucose but lacking sea salt yielded 44 positive wells (26.5%). Without glucose supplementation, 38 positive wells (22.9%) were recorded in media containing sea salt and 30 (18.1%) in media lacking sea salt.

Positive growth was recorded with each of the six polymers supplemented as culture substrates (Figure 2A). PS and PET yielded the highest numbers of positive wells, with 28 and 25 detections, representing 16.9% and 15.1% of all positive wells, respectively. Polymer-free control wells accounted for 26 positive wells (15.7%), 11 of which also lacked glucose supplementation. Thus, fungal growth was detected in some wells without either added polymer or glucose. Growth in these wells may have been supported by residual organic matter co-extracted with the microbial cells during detachment from the plastic surfaces, including extracellular biofilm components, necromass and other organic debris. Such carryover could also have contributed to growth in polymer-containing wells, complicating the attribution of fungal growth to polymer utilization. Therefore, at this stage, positive growth alone should not be interpreted as evidence of polymer utilization or degradation.

### Taxonomic diversity and environmental plastic associations of the cultivable fungal plastisphere

The 180 purified fungal isolates were assigned to 17 genera encompassing 36 taxa distributed across two fungal phyla (Figure 3A and Supplementary Table S3). Taxonomic identifications were established through sequencing of representative isolates following MSP-PCR-based dereplication. The phylogenetic tree was constructed using ITS sequences, while complementary genetic markers were used to refine taxonomic assignments. The fungal assemblage was largely dominated by Ascomycota, which accounted for 33 of the 36 identified taxa (91.7%), whereas three taxa (8.3%) belonged to Basidiomycota. The collection was primarily composed of filamentous fungi, but also included yeast and yeast-like taxa, notably *Sporobolomyces roseus*, *Aureobasidium pullulans* and *Hortaea werneckii*. Despite sequencing of multiple genetic markers, several taxa could not be identified at the species level and were therefore reported as “sp.” These unresolved identifications may reflect limited representation of closely related taxa in reference databases or the presence of potentially undescribed species to date. Distinguishing between these possibilities would require further taxonomic investigation, including additional loci or even whole-genome sequencing coupled with comparative genomic analyses.

**Figure 3.**
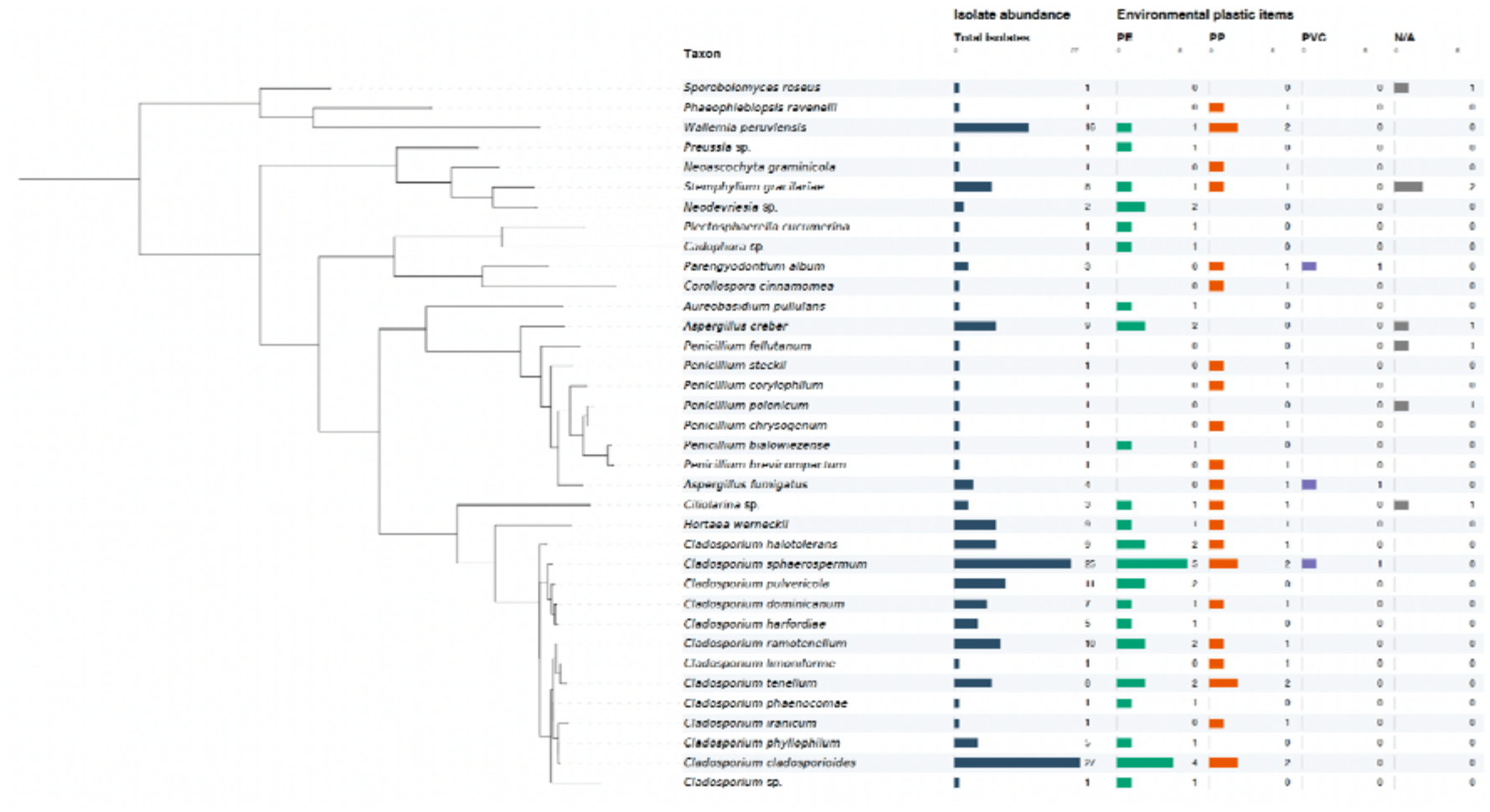
ITS-based phylogenetic diversity, isolate abundance and environmental plastic sources of the 36 fungal taxa recovered in this study. The phylogenetic tree was constructed using internal transcribed spacer (ITS) sequences. Additional genetic markers were sequenced to refine taxonomic identifications but were not included in the tree reconstruction. The first bar column indicates the total number of isolates assigned to each taxon (180 isolates in total). The four subsequent columns indicate the number of distinct environmental plastic items yielding each taxon, grouped by polymer composition. A single plastic item may contribute to several taxa. Numbers beside the bars indicate exact counts. The total-isolate column has its own scale, whereas the four environmental plastic columns share a common scale. *NB: Polymer categories refer to the environmental source items, irrespective of the substrates supplied during cultivation*.

The isolate collection exhibited a pronounced taxonomic imbalance, with *Cladosporium* clearly dominating the assemblage. Thirteen *Cladosporium* taxa were identified, representing 36.1% of the total taxon richness and accounting for 111 isolates (61.7% of the collection). In contrast, *Penicillium* displayed comparatively high species richness, with seven species representing 19.4% of the identified taxa, but contributed only to 4% of the total isolate abundance. Other frequently encountered genera included *Wallemia* (16 isolates, 8.9%), *Aspergillus* (13 isolates, 7.2%), *Hortaea* (nine isolates, 5.0%) and *Stemphylium* (eight isolates, 4.4%). At the taxon level, *Cladosporium cladosporioides* and *C. sphaerospermum* were the most abundant, accounting for 27 and 25 isolates, respectively (Figure 3B).

Although *Cladosporium* dominated both plastic morphologies (films and fragments), its relative abundance was particularly pronounced on films, where more than half of all isolates belonged to this genus. *Penicillium* exhibited a relatively balanced distribution between films and fragments. In contrast, *Corollospora* and *Aureobasidium* were exclusively detected only from films, whereas several genera, including *Sporobolomyces*, *Cadophora*, *Parengyodontium*, *Phaeophlebiopsis*, *Preussia*, *Plectosphaerella*, *Neodevriesia*, and *Neoascochyta*, were recovered exclusively from fragments. Genera such as *Aspergillus*, *Hortaea*, *Wallemia*, *Stemphylium* and *Ciliolarina* were associated with both plastic morphologies. Overall, the isolate assemblage recovered from films was dominated by a limited number of highly abundant genera, whereas fragments yielded a broader range of genera represented by relatively few isolates. These patterns describe differences in the recovered assemblages, without establishing an independent effect of plastic morphology.

Environmental plastic composition was also associated with differences in the observed taxonomic richness and distribution of recovered fungi. Among the 17 fungal genera identified across all samples, 12 were recovered from PE, 11 from PP, five from N/A items and three from PVC. At the taxon level, PE and PP yielded 22 and 21 taxa, respectively, compared with six from N/A items and three from PVC (Figure 3B). *Cladosporium* was recovered from PE, PP and PVC items, whereas no *Cladosporium* isolates were recovered from N/A plastics, which included rubber-based materials. These richness differences should however be considered in the context of the unequal numbers of environmental plastic items investigated within each composition category.

The distribution of fungi across environmental source plastics differed from their recovery across polymer-supplemented cultivation media. PVC source items exhibited the lowest observed genus richness, with only three genera recovered, yet PVC-containing culture conditions yielded 15 taxa belonging to five genera, jointly representing the highest taxon richness among the tested polymer substrates alongside PHBV. These contrasting patterns indicate that the diversity of fungi recovered from a given environmental polymer did not necessarily correspond to the diversity recovered in culture media containing that same polymer. For example, *Parengyodontium album* was recovered from an environmental PVC item through cultivation in a PCL-containing medium. This distinction thus separates the composition of the original colonized material from the conditions under which its associated fungi were subsequently cultivated.

The range of culture substrates yielding individual fungal taxa also varied considerably. Several taxa were recovered from cultures containing each of the six tested polymers (LDPE, PET, PVC, PCL, PS and PHBV), including *Cladosporium sphaerospermum*, *C. cladosporioides* and *Wallemia peruviensis*. *C. pulvericola*, *C. ramotenellum*, *C. tenellum* and *Stemphylium gracilariae* were each recovered from cultures containing five different polymer types. In contrast, *Aureobasidium pullulans*, *Penicillium brevicompactum*, *P. chrysogenum*, *P. polonicum*, *Cadophora* sp., *Preussia* sp., *Plectosphaerella cucumerina*, *Parengyodontium album*, *Cladosporium* sp. and *Phaeophlebiopsis ravenelii* were each recovered from cultures containing only one or two polymer types. PS- and PET-containing cultures yielded the highest numbers of positive wells, whereas PVC- and PHBV-containing cultures yielded the highest taxon richness. Thus, the frequency of positive cultures and the taxonomic breadth of recovered fungi differed among cultivation substrates. At this stage, these patterns indicate recovery under particular culture conditions rather than demonstrating utilization or degradation of the supplied polymers.

### Laser nephelometry screening identified polymer-utilisizing fungal candidates

From the constituted culture collection, nine representative isolates were selected for targeted screening of growth in media containing plastic polymers as the only added carbon source. Isolate selection was guided by growth patterns recorded during the initial high-throughput cultivation screening. Each isolate was evaluated with six polymers, namely LDPE, PET, PVC, PCL, PS and PHBV, in distilled-water-based or sea salt-supplemented medium, resulting in 12 conditions per isolate, each tested in triplicate.

Growth responses were evaluated using a threshold of 300 kRNU applied to baseline- and blank-corrected signals. Modified Gompertz models were fitted individually to the ascending phase of each replicate curve, up to the identified peak; subsequent decreases in signal were excluded from fitting. Conditions were retained when at least two positive replicates yielded acceptable fits (R² > 0.80) and concordant temporal trends. All three replicates were retained when mutually concordant, whereas two were retained when they formed the only concordant pair. Mean kinetic parameters were calculated from the retained individual models, while replicate-level estimates were used to visualize variability (Figure 4). Seven of the nine analyzed isolates met these criteria under at least one condition: *Cladosporium limoniforme* (isolate 34), *Cladosporium* sp. (isolate 43), *C. phyllophilum* (isolate 50), *Penicillium steckii* (isolate 64), *Preussia* sp. (isolate 128), *Hortaea werneckii* (isolate 133) and *Neoascochyta graminicola* (isolate 166). Overall, 33 of the 108 isolate-polymer-medium combinations were retained, comprising 16 conditions supported by three replicates and 17 supported by two replicates. Neither *Corollospora cinnamomea* (isolate 14) nor *Cadophora* sp. (isolate 60) yielded a condition satisfying the combined growth, model-fit and concordance criteria, although increases in signal were observed in some wells.

**Figure 4.**
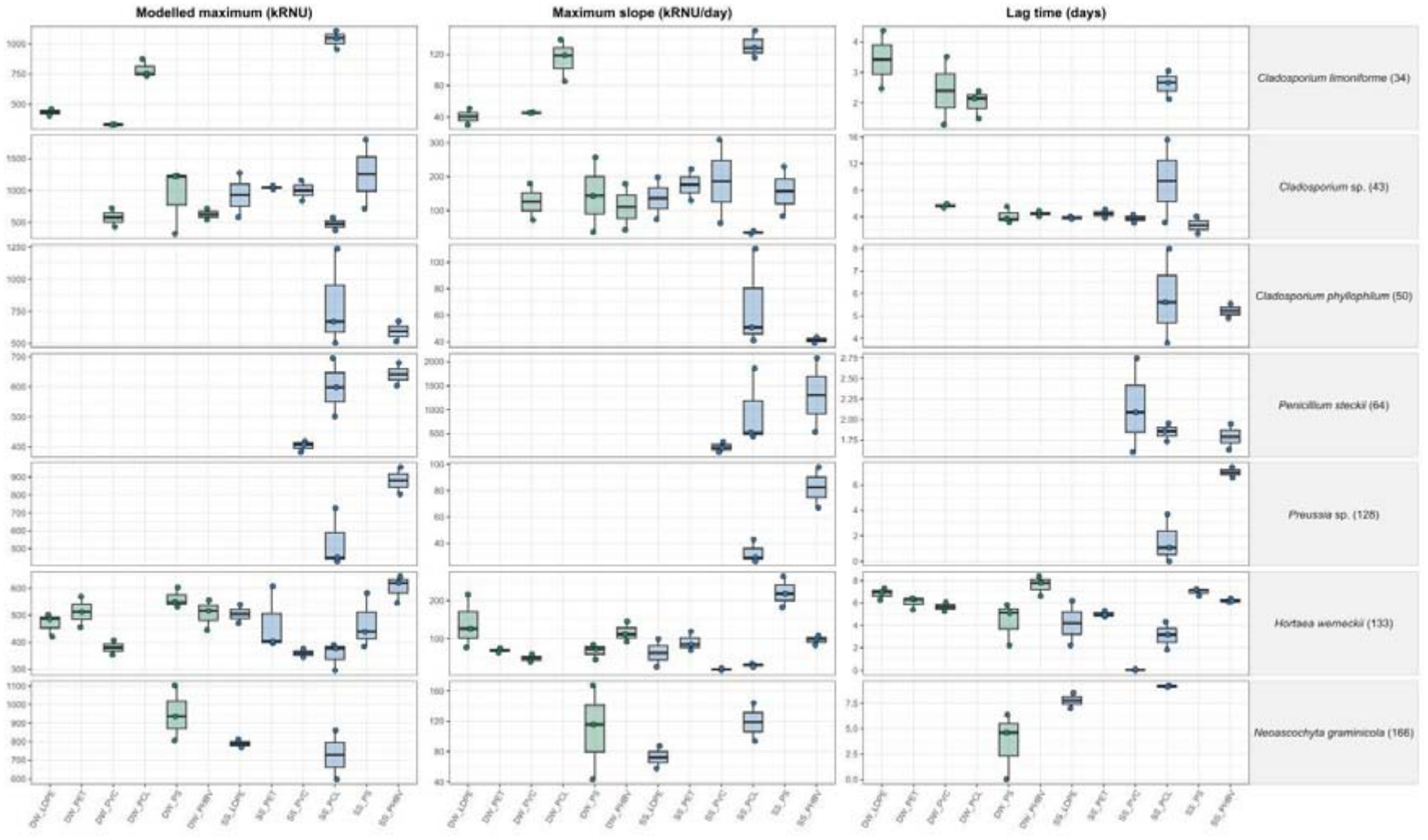
Individual kinetic parameters of fungal isolates displaying retained growth responses in polymer-containing media. Modified Gompertz models were fitted separately to the growth phase of each replicate, up to an identified, supported nephelometric peak. Columns show (A) the modelled maximum signal within the fitted observation period, (B) the maximum signal slope, and (C) the estimated lag time. Each row represents one isolate. Points indicate individual retained replicates (n = 2 or 3 per condition); boxes show the median and interquartile range, with whiskers extending to the most extreme values within 1.5 times the interquartile range. Conditions were retained when at least two replicates exceeded 300 kRNU in corrected signal, yielded acceptable model fits (R² ≥ 0.80), and exhibited concordant temporal trends. DW, distilled-water-based medium; SS, sea salt-supplemented medium. Colours distinguish the two medium conditions. Blank positions indicate conditions not meeting the combined acceptance criteria. Axis scales vary among panels. Maximum signal slopes are expressed in kRNU.day⁻¹ and do not represent biomass-specific growth rates.

Marked differences in growth-response profiles were observed among isolates. *H. werneckii* displayed the broadest profile, with 11 of the 12 conditions retained. This was accompanied by relatively modest signal amplitudes, with mean modelled maximum signals ranging from approximately 355 to 604 kRNU across retained conditions (Figure 4). Responses were recorded with all six polymers under sea salt supplementation and with all polymers except PCL in distilled-water-based medium. *Cladosporium* sp. also yielded responses across all six polymers, with eight conditions retained: PHBV, PS and PVC in distilled-water-based medium, and LDPE, PCL, PET, PS and PVC under sea salt supplementation. Its mean modelled maximum signals ranged from approximately 470 to 1,250 kRNU, with the highest value recorded in sea salt-supplemented PS medium (Figure 4).

The remaining isolates exhibited more restricted profiles. *C. limoniforme* yielded four retained conditions, involving LDPE, PCL and PVC in distilled-water-based medium and PCL under sea salt supplementation. *C. phyllophilum* and *Preussia* sp. each yielded retained responses only with PCL and PHBV under sea salt supplementation. *P. steckii* likewise met the acceptance criteria only in sea salt-supplemented medium, with responses recorded for PCL, PHBV and PVC. *N. graminicola* yielded three retained conditions: PS in distilled-water-based medium, and LDPE and PCL under sea salt supplementation (Figure 4).

Across isolates, more conditions were retained under sea salt supplementation than in distilled-water-based medium (21 versus 12). PCL-containing cultures yielded the largest number of retained conditions (eight), involving all seven responding isolates under at least one medium condition. PHBV and PVC each yielded six retained conditions, followed by LDPE and PS with five each, and PET with three. These counts summarize the distribution of accepted growth responses across the tested conditions; they do not establish salinity requirements or preferential polymer utilization.

Collectively, these results identified seven isolates displaying growth responses supported by at least two concordant replicates in polymer-containing media and provided kinetic information to guide their prioritization for further functional characterization. At this stage, these responses did not establish that the supplied polymers served as carbon sources or underwent degradation.

## Discussion

Our study provides new insights into the diversity, ecology and functional potential of fungi associated with beached plastics. By combining high-throughput cultivation, molecular identification and nephelometric screening, we recovered a collection of diverse viable plastic-associated fungi and identified isolates for further functional investigation. These findings highlight beached plastics as reservoirs of cultivable fungal diversity at the marine-terrestrial interface, while leaving open questions concerning the persistence, ecological activity and carbon sources of the recovered fungi.

### Beached plastics constitute an overlooked reservoir of cultivable fungal diversity

Beached plastic debris represent highly heterogeneous substrates occurring at the interface between marine, terrestrial and atmospheric compartments. Their associated microbial assemblages may therefore reflect contributions from marine exposure, terrestrial inputs and atmospheric deposition, as well as changes occurring after beaching. Despite occupying this unique environmental position, the diversity of fungi associated with these matrices remains poorly explored [35] (Ibrahim, 2026).

While most fungal plastisphere studies have primarily relied on culture-independent approaches (Burgaud et al., 2026; De Tender et al., 2017; Kettner et al., 2019; Kettner et al., 2017; Kirstein et al., 2018; Lacerda et al., 2020, 2022, 2024; Oberbeckmann et al., 2016; Philippe et al., 2023; Sérvulo et al., 2023; Yang et al., 2022), comparatively few investigations have focused on the cultivable fraction of plastic-associated fungal communities (Florio Furno et al., 2022; Kim et al., 2022; Philippe et al., 2024). In this context, the recovery of 180 isolates representing 36 taxa and 17 genera considerably extends current knowledge of the cultivable fungal communities inhabiting plastics debris items.

The fungal assemblage recovered in the present study was overwhelmingly dominated by Ascomycota, whereas Basidiomycota constituted only a minor fraction of the recovered taxa. This taxonomic distribution is consistent with previous studies investigating plastic-associated fungal communities in marine and coastal environments. For instance, Florio Furno et al., 2022, using a culture-dependent approach, reported that the cultivable microplastic-associated assemblage was dominated by Ascomycota (∼70%), followed by Basidiomycota (∼30%). Similarly, De Tender et al., 2017 found that fungal communities colonizing polyethylene (PE) sheets were primarily composed of members of the Ascomycota and Basidiomycota. In contrast, Kettner et al., 2017, employing culture-independent metabarcoding techniques, observed a predominance of Chytridiomycota, Cryptomycota and Ascomycota within the plastisphere mycobiota. Chytridiomycota and Cryptomycota are generally poorly represented among fungi recovered through conventional cultivation, highlighting the methodological bias associated with culture-dependent approaches and emphasizing the complementary nature of cultivation-based and molecular methods for characterizing fungal diversity on plastic substrates. Differences in environmental setting and sampling design may also contribute to these contrasting taxonomic profiles. Accordingly, the absence of these lineages from our collection should not be interpreted as evidence of their absence from the sampled plastics.

Within the recovered Ascomycota, the dominance of *Cladosporium* was particularly pronounced, with 13 taxa accounting for 111 isolates (61.7% of the collection). This combination of high taxon richness and frequent recovery makes members of this genus a prominent component of the cultivable assemblage examined here. However, isolate numbers reflect recovery under the experimental conditions rather than direct measurements of environmental abundance. Differences in propagule production, detachment from plastic surfaces and growth during cultivation could all contribute to the observed imbalance. Likewise, multiple isolates recovered from a single plastic item do not constitute independent evidence of widespread occurrence across environmental samples. Several taxa isolated in this study, including *Cladosporium cladosporioides* (De Tender et al., 2017; Yang et al., 2022), *C. halotolerans* (Yang et al., 2022) *Aureobasidium pullulans*, *C. ramotenellum*, *Parengyodontium album*, *Penicillium brevicompactum*, *P. bialowiezense*, and *Hortaea werneckii* have previously been reported from plastic-associated biofilms (De Tender et al., 2017; Florio Furno et al., 2022; Yang et al., 2022). The recurrent detection of these taxa across independent studies suggests that they can associate with plastic surfaces across different environmental settings. Collectively, these observations support the view that beached plastics can harbour diverse, viable fungal assemblages.

Among the 36 obtained taxa, three were identified as yeast or yeast-like fungi,namely *Aureobasidium pullulans*, *Sporobolomyces roseus* and *Hortaea werneckii*. Although they represented only a small proportion of the isolates (11 of 180; 6.1%), their presence is consistent with the widespread occurrence of yeasts in marine environments. Marine yeasts can exhibit considerable physiological adaptability, including tolerance to a range of environmental stresses, such as hyperosmotic conditions (Klein et al., 2017). Their physiological versatility is thought to underpin their ecological success and ability to colonize a broad diversity of marine niches (Nagano et al., 2010; Poli et al., 2018), with the notion that such traits could favour persistence on beached debris exposed to fluctuating moisture and salinity.

### Environmental occurrence and growth under controlled conditions reveal distinct fungal-plastic associations

The contrasting patterns observed between field-collected plastics and the microplate assay suggest that fungal occurrence on environmental plastics and fungal growth capacity in the presence of a given polymer may represent distinct ecological processes. Although PVC harboured the lowest genus richness among the field-collected plastics, it supported the highest taxon richness in the initial high-throughput cultivation assay. This discrepancy suggests that the absence or low occurrence of particular fungal taxa on a polymer in the environment does not necessarily reflect an inability to grow in contact with that polymer. However, the limited and unequal numbers of environmental items examined (seven PVC items, compared with 27 PE and 14 PP items) also constrained comparisons of recovered richness among polymer categories.

Differences in material formulation offer one possible explanation for the contrasting patterns observed for PVC. PVC formulations can contain substantial amounts of additives to facilitate processing and to modify material properties, including plasticisers such as phthalates in flexible PVC products (Rahman & Brazel, 2004). PVC can therefore present a chemical environment at the plastic surface that differs from that of other polymers and may influence microbial attachment and growth. These effects depend on the formulation of the material rather than polymer identity alone. Phthalates, which are commonly used as plasticisers in PVC, have been reported to exert inhibitory effects on certain microorganisms at sufficiently high concentrations. For example, Wright et al., (2020) found concentration-dependent limits to growth with phthalate in marine bacterial isolates affiliated with *Halomonas campaniensis* and *Mycobacterium houstonense*, despite their capacity to degrade plasticisers. Similarly, Gu et al., (2017) showed that di-n-butyl phthalate (DBP) significantly inhibited the growth of the freshwater microalgae *Scenedesmus obliquus* and *Chlorella pyrenoidosa* at concentrations ranging from 2 to 20 mg/L, accompanied by reductions in cell density and chlorophyll content and evidence of oxidative stress. These findings suggest that phthalates released from plastic materials could potentially influence microbial colonisation under certain environmental conditions. However, their effects are strongly dependent on phthalate identity, concentration, environmental conditions, and microbial species. These bacterial and algal responses provide mechanistic context but cannot be directly extrapolated to the fungi recovered here. Nevertheless, the presence of phthalates in PVC does not necessarily preclude fungal colonisation. Indeed, *Aureobasidium pullulans* has been shown to colonise phthalate-containing plasticised PVC (Webb et al., 2000), demonstrating that some fungi can tolerate or interact with components of the PVC matrix. Moreover, *Malassezia* spp. and *Aspergillus fumigatus* have been reported to contribute to the deterioration of PVC materials, including changes in surface structure and reductions in material mass (El-Dash et al., 2023). Such observations should nevertheless be distinguished from direct evidence of mineralization of the PVC backbone. Thus, the relatively low fungal colonisation recovery observed on PVC in the present study should not be interpreted as evidence of a general antifungal effect of PVC or its additives. Because neither additive composition nor release was measured in our samples, their contribution to the observed recovery patterns remains a hypothesis requiring targeted chemical and microbiological investigation.

Beyond material formulation, fungal occurrence on environmental plastics may also be influenced by additional factors, including surface weathering, biofilm development, nutrient availability, environmental conditions, and interactions with other microorganisms (Sun et al., 2023; Zhai et al., 2023). The colonization history of individual debris items may further contribute to these differences. Consequently, the fungal community observed on naturally occurring plastics may reflect a combination of dispersal, colonization history and environmental selection processes, whereas the microplate assay provides a more controlled assessment of fungal growth in media containing different polymers. However, growth in these media does not establish utilization of the supplied polymer: organic matter carried over with the environmental inoculum could support fungal proliferation. The environmental survey and cultivation assay therefore provide complementary information on fungal-plastic associations, while the carbon sources supporting growth remain to be determined.

### Environmental filtering may favour melanized fungi within the beached plastisphere

A striking feature of the fungal assemblage recovered in this study was the predominance of melanized fungi. In particular, species belonging to the genus *Cladosporium* accounted for 111 isolates (61.7%), while several additional dematiaceous taxa, including *Hortaea* (nine isolates), *Aureobasidium* (one isolate), *Cadophora* (one isolate), *Neodevriesia* (2 isolates) *Stemphylium* (eight isolates), were also isolated. Together, these five genera accounted for 132 of the 180 recovered isolates (73.3%), highlighting the predominance of taxa known for their melanization. Such taxonomic composition is consistent with environmental filtering favouring stress-tolerant fungi on exposed debris. Plastic debris stranded along coastlines experiences highly fluctuating and often extreme environmental conditions (Browne et al., 2010). Depending on their position and exposure history, beached plastics may undergo repeated cycles of solar irradiation, desiccation and rewetting, salinity fluctuations, oxidative stress and pronounced temperature variations. Under these conditions, melanization may confer a selective advantage. Melanin is widely recognized as a multifunctional protective pigment that can enhance resistance against ultraviolet radiation, reactive oxygen species, osmotic stress and water loss, thereby potentially improving fungal fitness in exposed environments (Pombeiro-Sponchiado et al., 2017). These protective effects provide a plausible explanation for the frequent recovery of melanized taxa, although the environmental stresses experienced by the sampled items were not measured here.

Interestingly, Dąbrowska et al., (2026), investigating Arctic beached plastics, also discussed melanization as a potentially relevant trait in the plastisphere. In terrestrial plastic-associated assemblages, Gkoutselis et al., (2021) reported melanized taxa, extending this ecological question beyond marine environments. The recurrent occurrence of melanized taxa across geographically distant ecosystems therefore raises the possibility that melanization constitutes a widespread ecological strategy within the fungal plastisphere. Future comparative studies integrating functional traits and genomics will be required to determine whether melanization directly contributes to plastic colonization and persistence or simply reflects adaptation to the harsh environmental conditions experienced by exposed plastic debris. Comparisons between plastic and natural substrates, combined with controlled stress-exposure experiments and, if feasible, melanin biosynthesis modulation, would help distinguish these explanations.

### From growth screening to functional validation

The laser nephelometry screening revealed distinct response profiles among the seven retained isolates, providing a basis for candidate selection beyond their taxonomic affiliation. *Hortaea werneckii* responded under almost all tested conditions, whereas *Cladosporium* sp. produced higher maximum signals under a more restricted set of conditions.

The broad response profile of *H. werneckii* is particularly interesting in light of previous reports of polyurethane utilization by this species by (Ling et al., 2024). These authors described the marine sediment isolate *H. werneckii* M-3 as capable of using polyester polyurethane as its sole carbon source and identified candidate degradation-related genes in its genome. Our results extend the range of polymer-containing conditions under which a different isolate of this species displayed reproducible responses. Together, these observations support further investigation of different representatives of *H. werneckii*.

PCL-containing media yielded retained responses for all seven responding isolates, making this polymer the most broadly represented substrate in our screening. This pattern is consistent with the widespread PCL-hydrolysing activity reported among marine plastic-associated fungi. Kim et al., (2022) recovered 262 fungal strains representing 108 species from coastal PET debris and detected PCL-clearing activity in 87 species, including several *Cladosporium* species. Their findings also illustrate that the environmental polymer from which a fungus is recovered is not necessarily correlated to the substrate on which functional activity is subsequently detected. In our study, the responses of *C. limoniforme*, *C. phyllophilum* and *Cladosporium* sp. in PCL-containing media therefore identified relevant candidates for complementary hydrolysis assays.

Rohrbach et al., 2024 found that plastic supplementation stimulated growth of the melanized fungus *Capnodium coffeae*, whereas isotope tracing revealed only minor assimilation of polystyrene-derived carbon and trace mineralization. This experimental separation between growth stimulation and carbon conversion is directly relevant to our results: reproducible increases in polymer-containing wells can identify promising fungal-material associations without demonstrating that the polymer backbone supported the observed growth. Fungal growth could also have been supported by leached plastic additives, including plasticisers where present, rather than by carbon derived from the polymer backbone itself. The particularly high signals recorded for *Cladosporium* sp. in PS-containing medium therefore justify targeted investigation, but do not establish PS utilization at this stage. Nevertheless, the contrasting response profiles provide a practical basis for prioritizing isolate-polymer combinations for further investigation. This prioritization should also account for medium composition, as the responses observed in this study varied with sea salt supplementation.

### Sea salt supplementation may favour growth responses in certain isolates

The used laser nephelometry screening revealed that growth responses in polymer-containing media varied with sea salt supplementation. While some fungi displayed comparable growth both with and without sea salts, others exhibited clear salinity-dependent responses, with polymer utilization either enhanced or reduced under marine conditions. Overall, 21 conditions were retained in sea salt-supplemented medium, compared with 12 in distilled water-based medium. However, these counts describe the distribution of responses meeting our acceptance criteria rather than a quantified stimulation of growth by salinity. These observations indicated that sea salt supplementation not only affected fungal growth but may also influence the metabolic processes involved in the utilization of polymeric substrates.

Salinity represents one of the major environmental filters shaping microbial communities across coastal ecosystems and is known to affect fungal physiology (Amend et al., 2019; Burgaud, 2022; Peng et al., 2024). Osmotic stress can require cellular adjustments in ion homeostasis, compatible solute synthesis, membrane remodelling and oxidative stress protection, potentially altering the allocation of resources between maintenance and growth (Pérez-Llano et al., 2020). Interestingly, the responses observed in the selected isolates were highly isolate- and condition-specific. For example, while *P. steckii*, *C. phyllophilum* and *Preussia* sp. yielded responses exclusively under sea salt supplementation, *H. werneckii* responded under both medium conditions with nearly all polymers. Such contrasting behaviours suggest that growth responses in polymer-containing media are multifactorial, depending on the combination of the considered isolate, supplied polymer and medium composition. Recent evolutionary studies provide a broader context for these physiological differences. Comparative analyses of species within the yeast genus *Kluyveromyces* suggested that adaptation to marine environments is accompanied by physiological and genomic changes affecting carbon metabolism and stress tolerance, including reduced fermentative capacity and increased salt tolerance in marine representatives (Christensen et al., 2026). Although these findings do not address plastic utilization, they illustrate how environmental transitions can jointly shape fungal metabolism and responses to salinity. Likewise, the black yeast *Hortaea werneckii*, one of the best-characterized models of fungal halotolerance, combines physiological plasticity with molecular mechanisms of osmoadaptation that enable growth across a remarkably wide range of salinities (Plemenitaš et al., 2008). The broad response profile of the selected *H. werneckii* isolate is consistent with this physiological versatility, although its relatively modest maximum nephelometric signals show that response breadth does not necessarily imply high growth.

Although our experimental design did not discriminate between phenotypic plasticity and genetically fixed adaptation, the contrasting profiles observed support the inclusion of different salinity conditions when prioritizing fungal candidates for further investigation. Because most taxa were represented by a single isolate, these profiles cannot yet be generalized to species-level ecological strategies. Experiments incorporating salinity gradients and direct measurements of polymer-derived carbon assimilation would help determine whether sea salt supplementation influences fungal growth alone or also affects polymer utilization.

Taken together, the isolate-specific growth profiles and responses to sea salt supplementation provide a basis for selecting candidates and culture conditions for further functional validation. The next step is to connect these growth responses to measurable changes in the supplied materials and to the fate of their carbon. Černoša et al., (2024) combined fungal respirometric screening with SEM, FTIR and Raman spectroscopy, illustrating how complementary measurements can strengthen candidate evaluation. More directly, Vaksmaa et al., (2024) demonstrated mineralization of UV-pretreated polyethylene by the marine fungus *Parengyodontium album* using isotope-labelled material, reporting a rate of 0.044% of the initially supplied PE per day under their experimental conditions. Applied to our candidates, measurements of polymer molecular-weight changes and released products, followed, when feasible, by isotope tracing into biomass and CO□, would distinguish material alteration, carbon assimilation and mineralization. Such analyses would establish whether the reproducible responses identified here translate into polymer conversion and determine how medium composition influences this activity.

Beached plastics collected from two coastal sites in Tenerife yielded 180 fungal isolates assigned to 36 taxa and 17 genera, demonstrating their role as reservoirs of cultivable fungal diversity. Ascomycota dominated the collection, with five genera known for melanization accounting for 72.2% of recovered isolates, a pattern consistent with the recovery of stress-tolerant fungi from exposed debris. Environmental source associations and laboratory growth profiles provided complementary information, emphasizing the distinction between fungal occurrence on beached plastics and responses to polymers supplied during cultivation. Targeted laser nephelometry screening identified seven isolates with reproducible growth responses in polymer-containing media. Their contrasting response breadths and signal amplitudes, together with variation associated with sea salt supplementation, provide a basis for selecting candidates and conditions for further investigation. The resulting culture collection and screening workflow connect biodiversity exploration with functional assessment, while maintaining a clear distinction between growth in polymer-containing media and demonstrated polymer utilization or degradation.

## Acknowledgments

We thank Amélie Weill, Director of the Université de Bretagne Occidentale Culture Collection (UBOCC), for facilitating the deposition and preservation of the fungal isolates. We warmly thank Ika Paul-Pont for providing access to IRTF facilities, as well as for insightful and stimulating scientific discussions. We also thank all partners of the PLAST4H2 project (*Plastic circularity through an efficient detection, collection and valorisation into Hydrogen and value-added products)* for their valuable discussions and scientific exchanges throughout the project.

## Funding

This work was supported by the PLAST4H2 project (*Plastic circularity through an efficient detection, collection and valorisation into Hydrogen and value-added products*; project no. EAPA 0018/2022), co-funded by the European Union under the Interreg Atlantic Area 2021-2027 Programme.

## Author contribution

Juliette Illien: Investigation, Formal analysis, Data curation, Writing - original draft, Writing - review & editing.

Alfredo de La Moneda: Resources, Writing - review & editing.

Tom Rainbow: Data curation, Writing - review & editing.

Emmanuel Coton: Funding acquisition, Project administration, Supervision, Validation, Writing - review & editing.

Gaëtan Burgaud: Funding acquisition, Project administration, Supervision, Validation, Writing - original draft, Writing - review & editing.

## Data availability

All laser nephelometry data, associated R scripts and FTIR spectra used to characterize the environmental plastic items are available in the GitLab repository at https://gitlab.com/beached_fungi/plast4h2. All nucleotide sequences generated in this study have been deposited in GenBank, and their accession numbers are provided in Supplementary Table S2. The fungal isolates have been deposited in the Université de Bretagne Occidentale Culture Collection (UBOCC, https://www.univ-brest.fr/ubocc/fr).

## Declaration of AI-assisted technologies in the writing process

During the preparation of this manuscript, the authors used Mistral AI to assist with language editing, improvement of clarity and readability. The tool was also used to assist with the debugging of R scripts for data visualization and analyses. All AI-assisted outputs were critically reviewed, verified, and edited by the authors.

---

**Supplementary Table S1.**
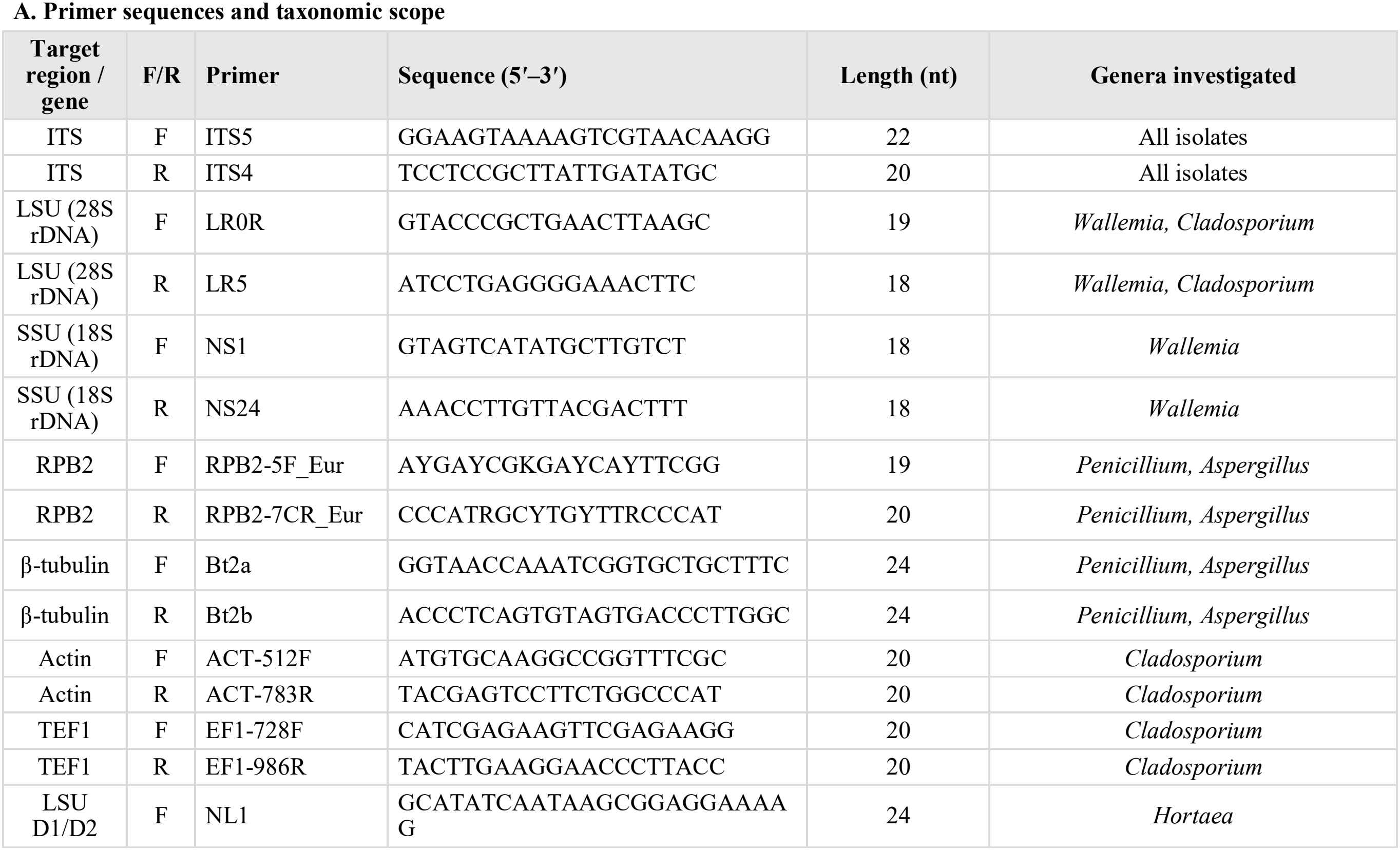
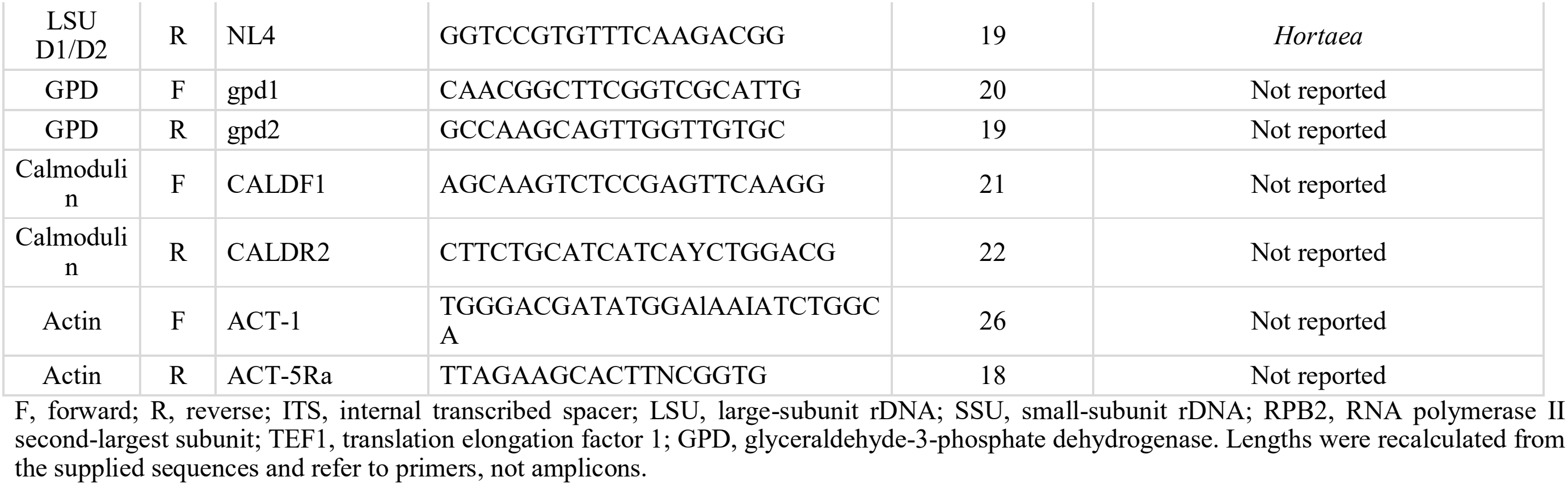
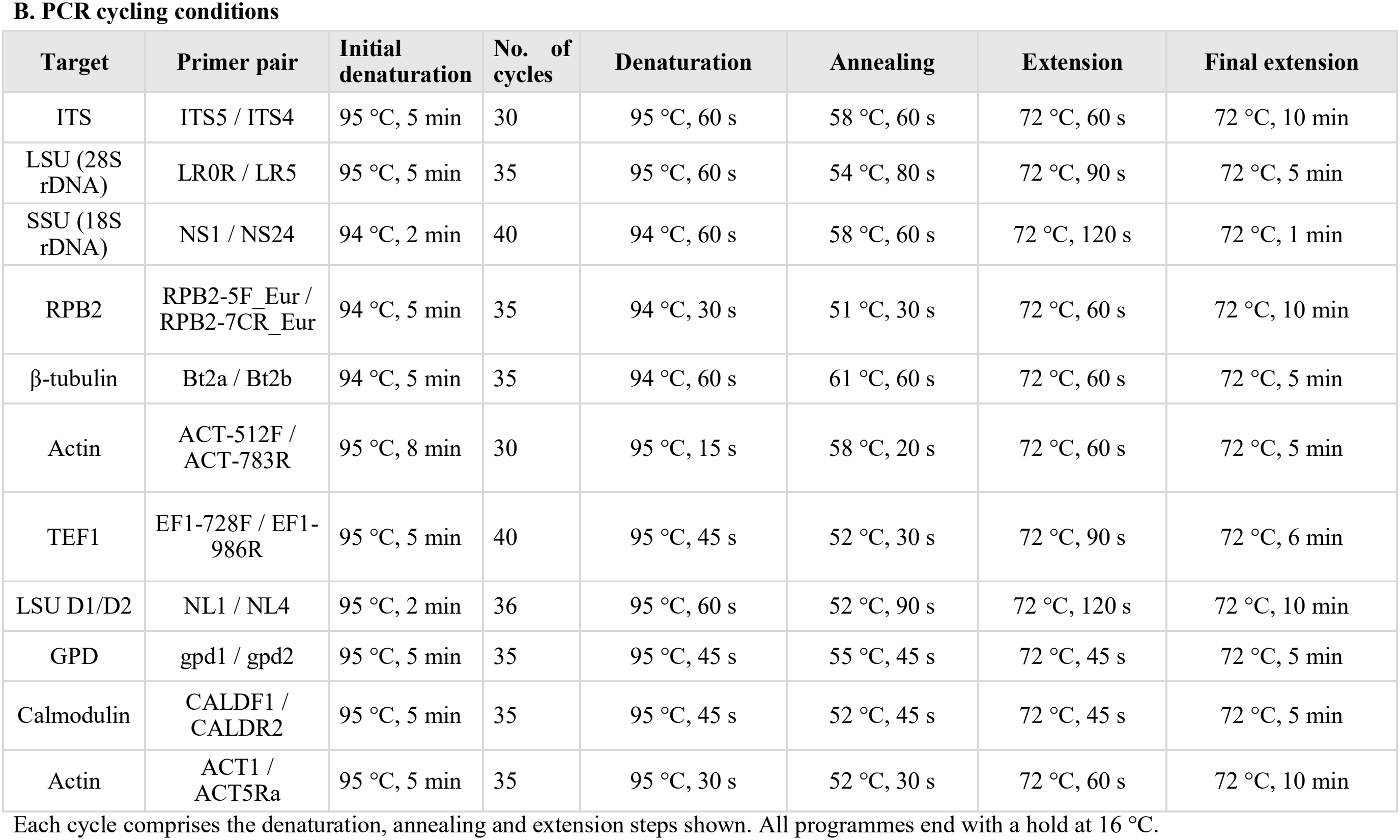
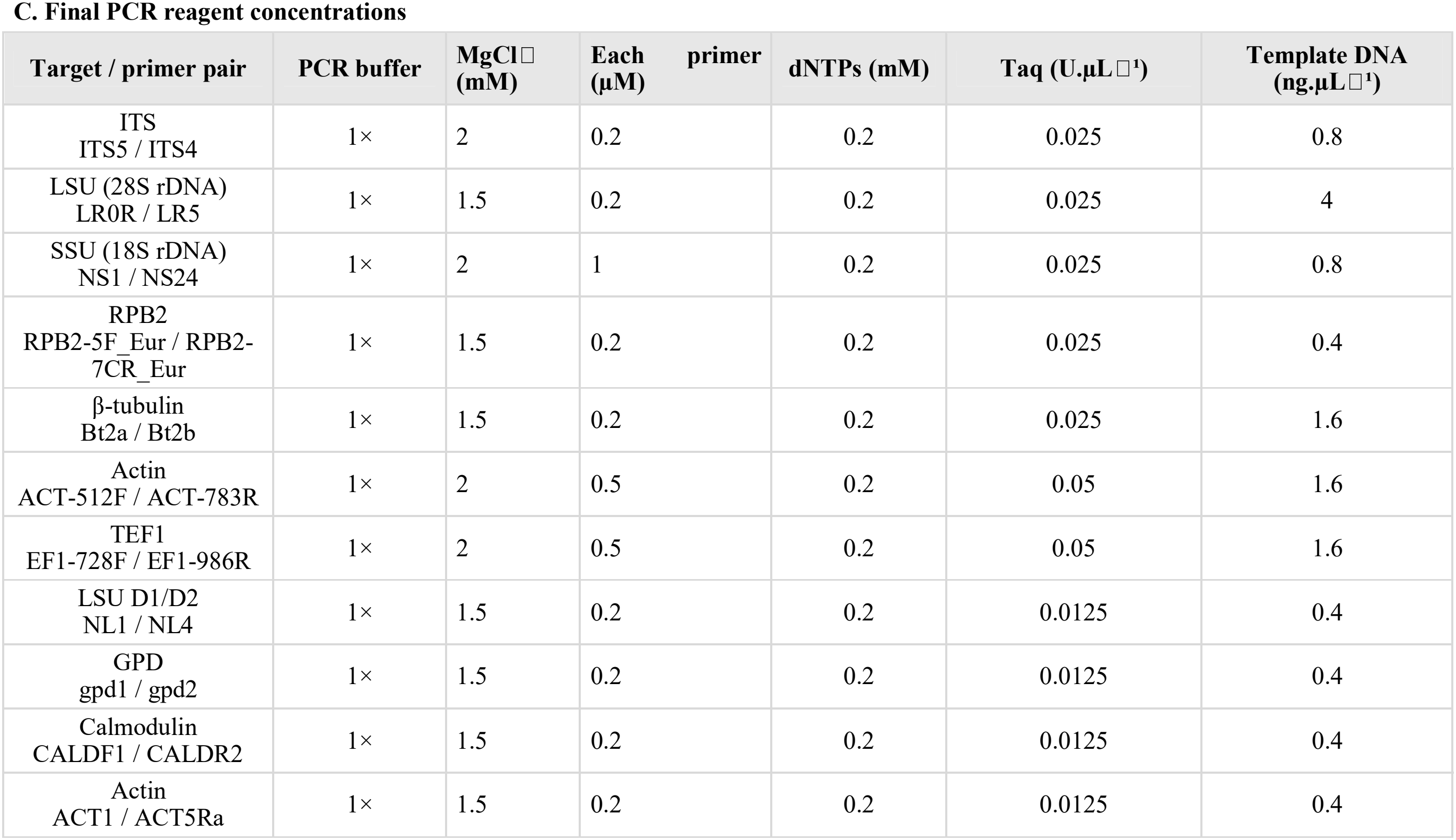

**Supplementary Table S2.**
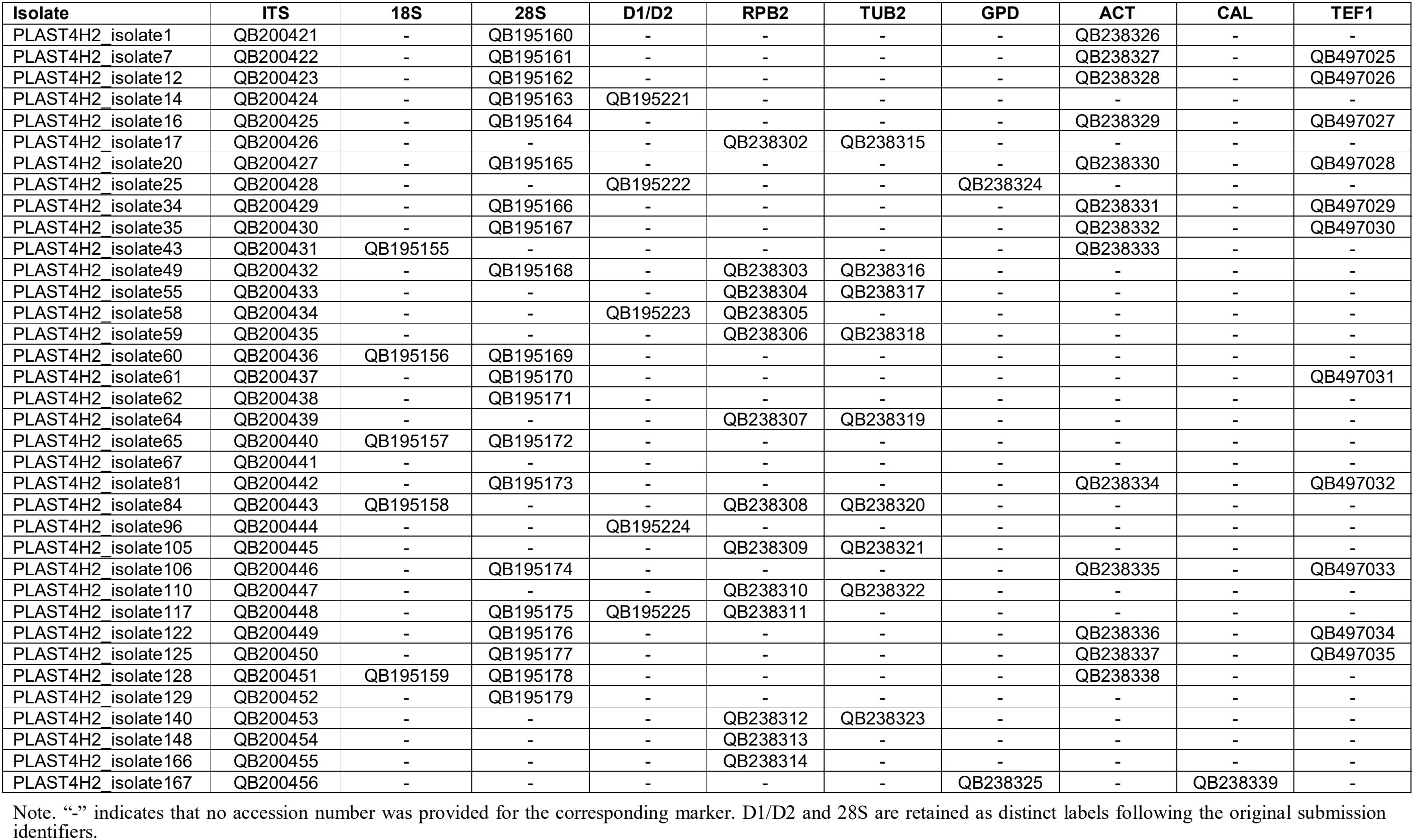
GenBank accession numbers of nucleotide sequences obtained from fungal isolates recovered from beached plastics.

**Supplementary Table S3.**
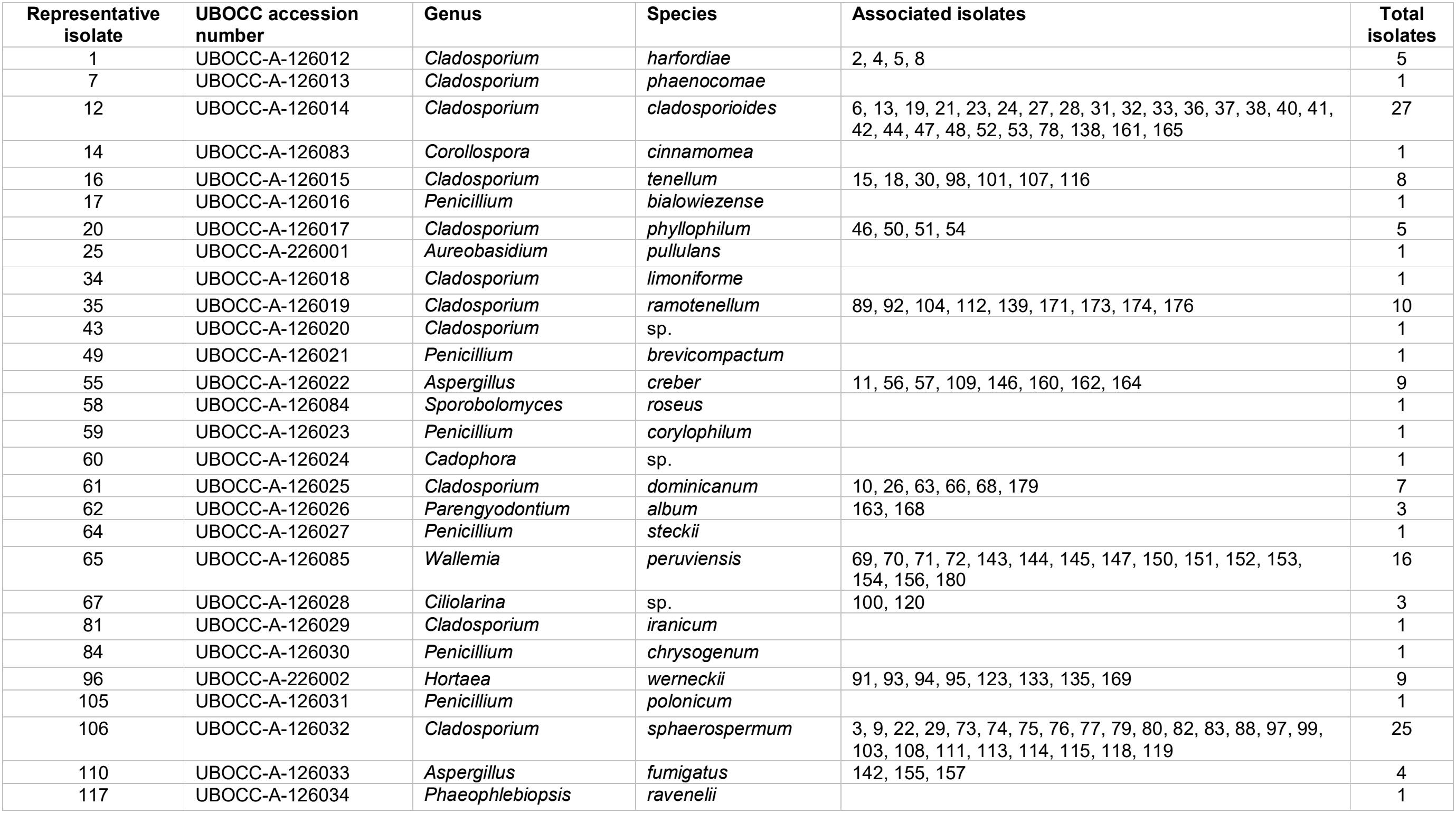
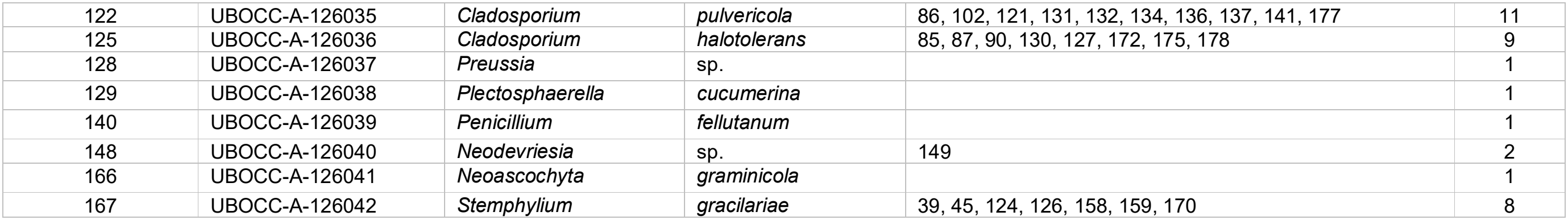
Inventory, taxonomic assignments and MSP-PCR-based dereplication of fungal isolates recovered from beached plastics. The table provides the taxonomic affiliation, representative isolate identifier, UBOCC culture collection accession number, associated isolates and total number of isolates assigned to each taxon.

## Notes

https://gitlab.com/beached_fungi/plast4h2

### Competing Interest Statement

The authors have declared no competing interest.

