## Supplementary Table 1 for "Beached plastics as reservoirs of cultivable fungal diversity: from high-throughput culturomics to functional screening"

**Supplementary Table S1**

**A. Primer sequences and taxonomic scope**

| **Target region / gene** | **F/R** | **Primer** | **Sequence (5′–3′)** | **Length (nt)** | **Genera investigated** |
| --- | --- | --- | --- | --- | --- |
| ITS | F | ITS5 | GGAAGTAAAAGTCGTAACAAGG | 22 | All isolates |
| ITS | R | ITS4 | TCCTCCGCTTATTGATATGC | 20 | All isolates |
| LSU (28S rDNA) | F | LR0R | GTACCCGCTGAACTTAAGC | 19 | *Wallemia, Cladosporium* |
| LSU (28S rDNA) | R | LR5 | ATCCTGAGGGGAAACTTC | 18 | *Wallemia, Cladosporium* |
| SSU (18S rDNA) | F | NS1 | GTAGTCATATGCTTGTCT | 18 | *Wallemia* |
| SSU (18S rDNA) | R | NS24 | AAACCTTGTTACGACTTT | 18 | *Wallemia* |
| RPB2 | F | RPB2-5F_Eur | AYGAYCGKGAYCAYTTCGG | 19 | *Penicillium, Aspergillus* |
| RPB2 | R | RPB2-7CR_Eur | CCCATRGCYTGYTTRCCCAT | 20 | *Penicillium, Aspergillus* |
| β-tubulin | F | Bt2a | GGTAACCAAATCGGTGCTGCTTTC | 24 | *Penicillium, Aspergillus* |
| β-tubulin | R | Bt2b | ACCCTCAGTGTAGTGACCCTTGGC | 24 | *Penicillium, Aspergillus* |
| Actin | F | ACT-512F | ATGTGCAAGGCCGGTTTCGC | 20 | *Cladosporium* |
| Actin | R | ACT-783R | TACGAGTCCTTCTGGCCCAT | 20 | *Cladosporium* |
| TEF1 | F | EF1-728F | CATCGAGAAGTTCGAGAAGG | 20 | *Cladosporium* |
| TEF1 | R | EF1-986R | TACTTGAAGGAACCCTTACC | 20 | *Cladosporium* |
| LSU D1/D2 | F | NL1 | GCATATCAATAAGCGGAGGAAAAG | 24 | *Hortaea* |
| LSU D1/D2 | R | NL4 | GGTCCGTGTTTCAAGACGG | 19 | *Hortaea* |
| GPD | F | gpd1 | CAACGGCTTCGGTCGCATTG | 20 | Not reported |
| GPD | R | gpd2 | GCCAAGCAGTTGGTTGTGC | 19 | Not reported |
| Calmodulin | F | CALDF1 | AGCAAGTCTCCGAGTTCAAGG | 21 | Not reported |
| Calmodulin | R | CALDR2 | CTTCTGCATCATCAYCTGGACG | 22 | Not reported |
| Actin | F | ACT-1 | TGGGACGATATGGAlAAIATCTGGCA | 26 | Not reported |
| Actin | R | ACT-5Ra | TTAGAAGCACTTNCGGTG | 18 | Not reported |

F, forward; R, reverse; ITS, internal transcribed spacer; LSU, large-subunit rDNA; SSU, small-subunit rDNA; RPB2, RNA polymerase II second-largest subunit; TEF1, translation elongation factor 1; GPD, glyceraldehyde-3-phosphate dehydrogenase. Lengths were recalculated from the supplied sequences and refer to primers, not amplicons.

**B. PCR cycling conditions**

| **Target** | **Primer pair** | **Initial denaturation** | **No. of cycles** | **Denaturation** | **Annealing** | **Extension** | **Final extension** |
| --- | --- | --- | --- | --- | --- | --- | --- |
| ITS | ITS5 / ITS4 | 95 °C, 5 min | 30 | 95 °C, 60 s | 58 °C, 60 s | 72 °C, 60 s | 72 °C, 10 min |
| LSU (28S rDNA) | LR0R / LR5 | 95 °C, 5 min | 35 | 95 °C, 60 s | 54 °C, 80 s | 72 °C, 90 s | 72 °C, 5 min |
| SSU (18S rDNA) | NS1 / NS24 | 94 °C, 2 min | 40 | 94 °C, 60 s | 58 °C, 60 s | 72 °C, 120 s | 72 °C, 1 min |
| RPB2 | RPB2-5F_Eur / RPB2-7CR_Eur | 94 °C, 5 min | 35 | 94 °C, 30 s | 51 °C, 30 s | 72 °C, 60 s | 72 °C, 10 min |
| β-tubulin | Bt2a / Bt2b | 94 °C, 5 min | 35 | 94 °C, 60 s | 61 °C, 60 s | 72 °C, 60 s | 72 °C, 5 min |
| Actin | ACT-512F / ACT-783R | 95 °C, 8 min | 30 | 95 °C, 15 s | 58 °C, 20 s | 72 °C, 60 s | 72 °C, 5 min |
| TEF1 | EF1-728F / EF1-986R | 95 °C, 5 min | 40 | 95 °C, 45 s | 52 °C, 30 s | 72 °C, 90 s | 72 °C, 6 min |
| LSU D1/D2 | NL1 / NL4 | 95 °C, 2 min | 36 | 95 °C, 60 s | 52 °C, 90 s | 72 °C, 120 s | 72 °C, 10 min |
| GPD | gpd1 / gpd2 | 95 °C, 5 min | 35 | 95 °C, 45 s | 55 °C, 45 s | 72 °C, 45 s | 72 °C, 5 min |
| Calmodulin | CALDF1 / CALDR2 | 95 °C, 5 min | 35 | 95 °C, 45 s | 52 °C, 45 s | 72 °C, 45 s | 72 °C, 5 min |
| Actin | ACT1 / ACT5Ra | 95 °C, 5 min | 35 | 95 °C, 30 s | 52 °C, 30 s | 72 °C, 60 s | 72 °C, 10 min |

Each cycle comprises the denaturation, annealing and extension steps shown. All programmes end with a hold at 16 °C.

**C. Final PCR reagent concentrations**

| **Target / primer pair** | **PCR buffer** | **MgCl₂ (mM)** | **Each primer (µM)** | **dNTPs (mM)** | **Taq (U.µL⁻¹)** | **Template DNA (ng.µL⁻¹)** |
| --- | --- | --- | --- | --- | --- | --- |
| ITS ITS5 / ITS4 | 1× | 2 | 0.2 | 0.2 | 0.025 | 0.8 |
| LSU (28S rDNA) LR0R / LR5 | 1× | 1.5 | 0.2 | 0.2 | 0.025 | 4 |
| SSU (18S rDNA) NS1 / NS24 | 1× | 2 | 1 | 0.2 | 0.025 | 0.8 |
| RPB2 RPB2-5F_Eur / RPB2-7CR_Eur | 1× | 1.5 | 0.2 | 0.2 | 0.025 | 0.4 |
| β-tubulin Bt2a / Bt2b | 1× | 1.5 | 0.2 | 0.2 | 0.025 | 1.6 |
| Actin ACT-512F / ACT-783R | 1× | 2 | 0.5 | 0.2 | 0.05 | 1.6 |
| TEF1 EF1-728F / EF1-986R | 1× | 2 | 0.5 | 0.2 | 0.05 | 1.6 |
| LSU D1/D2 NL1 / NL4 | 1× | 1.5 | 0.2 | 0.2 | 0.0125 | 0.4 |
| GPD gpd1 / gpd2 | 1× | 1.5 | 0.2 | 0.2 | 0.0125 | 0.4 |
| Calmodulin CALDF1 / CALDR2 | 1× | 1.5 | 0.2 | 0.2 | 0.0125 | 0.4 |
| Actin ACT1 / ACT5Ra | 1× | 1.5 | 0.2 | 0.2 | 0.0125 | 0.4 |
