## Supplementary Table 2 for "Beached plastics as reservoirs of cultivable fungal diversity: from high-throughput culturomics to functional screening"

**Supplementary Table S2.** GenBank accession numbers of nucleotide sequences obtained from fungal isolates recovered from beached plastics.

| **Isolate** | **ITS** | **18S** | **28S** | **D1/D2** | **RPB2** | **TUB2** | **GPD** | **ACT** | **CAL** | **TEF1** |
| --- | --- | --- | --- | --- | --- | --- | --- | --- | --- | --- |
| PLAST4H2_isolate1 | QB200421 | - | QB195160 | - | - | - | - | QB238326 | - | - |
| PLAST4H2_isolate7 | QB200422 | - | QB195161 | - | - | - | - | QB238327 | - | QB497025 |
| PLAST4H2_isolate12 | QB200423 | - | QB195162 | - | - | - | - | QB238328 | - | QB497026 |
| PLAST4H2_isolate14 | QB200424 | - | QB195163 | QB195221 | - | - | - | - | - | - |
| PLAST4H2_isolate16 | QB200425 | - | QB195164 | - | - | - | - | QB238329 | - | QB497027 |
| PLAST4H2_isolate17 | QB200426 | - | - | - | QB238302 | QB238315 | - | - | - | - |
| PLAST4H2_isolate20 | QB200427 | - | QB195165 | - | - | - | - | QB238330 | - | QB497028 |
| PLAST4H2_isolate25 | QB200428 | - | - | QB195222 | - | - | QB238324 | - | - | - |
| PLAST4H2_isolate34 | QB200429 | - | QB195166 | - | - | - | - | QB238331 | - | QB497029 |
| PLAST4H2_isolate35 | QB200430 | - | QB195167 | - | - | - | - | QB238332 | - | QB497030 |
| PLAST4H2_isolate43 | QB200431 | QB195155 | - | - | - | - | - | QB238333 | - | - |
| PLAST4H2_isolate49 | QB200432 | - | QB195168 | - | QB238303 | QB238316 | - | - | - | - |
| PLAST4H2_isolate55 | QB200433 | - | - | - | QB238304 | QB238317 | - | - | - | - |
| PLAST4H2_isolate58 | QB200434 | - | - | QB195223 | QB238305 | - | - | - | - | - |
| PLAST4H2_isolate59 | QB200435 | - | - | - | QB238306 | QB238318 | - | - | - | - |
| PLAST4H2_isolate60 | QB200436 | QB195156 | QB195169 | - | - | - | - | - | - | - |
| PLAST4H2_isolate61 | QB200437 | - | QB195170 | - | - | - | - | - | - | QB497031 |
| PLAST4H2_isolate62 | QB200438 | - | QB195171 | - | - | - | - | - | - | - |
| PLAST4H2_isolate64 | QB200439 | - | - | - | QB238307 | QB238319 | - | - | - | - |
| PLAST4H2_isolate65 | QB200440 | QB195157 | QB195172 | - | - | - | - | - | - | - |
| PLAST4H2_isolate67 | QB200441 | - | - | - | - | - | - | - | - | - |
| PLAST4H2_isolate81 | QB200442 | - | QB195173 | - | - | - | - | QB238334 | - | QB497032 |
| PLAST4H2_isolate84 | QB200443 | QB195158 | - | - | QB238308 | QB238320 | - | - | - | - |
| PLAST4H2_isolate96 | QB200444 | - | - | QB195224 | - | - | - | - | - | - |
| PLAST4H2_isolate105 | QB200445 | - | - | - | QB238309 | QB238321 | - | - | - | - |
| PLAST4H2_isolate106 | QB200446 | - | QB195174 | - | - | - | - | QB238335 | - | QB497033 |
| PLAST4H2_isolate110 | QB200447 | - | - | - | QB238310 | QB238322 | - | - | - | - |
| PLAST4H2_isolate117 | QB200448 | - | QB195175 | QB195225 | QB238311 | - | - | - | - | - |
| PLAST4H2_isolate122 | QB200449 | - | QB195176 | - | - | - | - | QB238336 | - | QB497034 |
| PLAST4H2_isolate125 | QB200450 | - | QB195177 | - | - | - | - | QB238337 | - | QB497035 |
| PLAST4H2_isolate128 | QB200451 | QB195159 | QB195178 | - | - | - | - | QB238338 | - | - |
| PLAST4H2_isolate129 | QB200452 | - | QB195179 | - | - | - | - | - | - | - |
| PLAST4H2_isolate140 | QB200453 | - | - | - | QB238312 | QB238323 | - | - | - | - |
| PLAST4H2_isolate148 | QB200454 | - | - | - | QB238313 | - | - | - | - | - |
| PLAST4H2_isolate166 | QB200455 | - | - | - | QB238314 | - | - | - | - | - |
| PLAST4H2_isolate167 | QB200456 | - | - | - | - | - | QB238325 | - | QB238339 | - |

Note. “-” indicates that no accession number was provided for the corresponding marker. D1/D2 and 28S are retained as distinct labels following the original submission identifiers.
