## Supplementary Table 3 for "Beached plastics as reservoirs of cultivable fungal diversity: from high-throughput culturomics to functional screening"

**Supplementary Table S3.** Inventory, taxonomic assignments and MSP-PCR-based dereplication of fungal isolates recovered from beached plastics. The table provides the taxonomic affiliation, representative isolate identifier, UBOCC culture collection accession number, associated isolates and total number of isolates assigned to each taxon.

| **Representative isolate** | **UBOCC accession number** | **Genus** | **Species** | **Associated isolates** | **Total isolates** |
| --- | --- | --- | --- | --- | --- |
| 1 | UBOCC-A-126012 | *Cladosporium* | *harfordiae* | 2, 4, 5, 8 | 5 |
| 7 | UBOCC-A-126013 | *Cladosporium* | *phaenocomae* |  | 1 |
| 12 | UBOCC-A-126014 | *Cladosporium* | *cladosporioides* | 6, 13, 19, 21, 23, 24, 27, 28, 31, 32, 33, 36, 37, 38, 40, 41, 42, 44, 47, 48, 52, 53, 78, 138, 161, 165 | 27 |
| 14 | UBOCC-A-126083 | *Corollospora* | *cinnamomea* |  | 1 |
| 16 | UBOCC-A-126015 | *Cladosporium* | *tenellum* | 15, 18, 30, 98, 101, 107, 116 | 8 |
| 17 | UBOCC-A-126016 | *Penicillium* | *bialowiezense* |  | 1 |
| 20 | UBOCC-A-126017 | *Cladosporium* | *phyllophilum* | 46, 50, 51, 54 | 5 |
| 25 | UBOCC-A-226001 | *Aureobasidium* | *pullulans* |  | 1 |
| 34 | UBOCC-A-126018 | *Cladosporium* | *limoniforme* |  | 1 |
| 35 | UBOCC-A-126019 | *Cladosporium* | *ramotenellum* | 89, 92, 104, 112, 139, 171, 173, 174, 176 | 10 |
| 43 | UBOCC-A-126020 | *Cladosporium* | sp. |  | 1 |
| 49 | UBOCC-A-126021 | *Penicillium* | *brevicompactum* |  | 1 |
| 55 | UBOCC-A-126022 | *Aspergillus* | *creber* | 11, 56, 57, 109, 146, 160, 162, 164 | 9 |
| 58 | UBOCC-A-126084 | *Sporobolomyces* | *roseus* |  | 1 |
| 59 | UBOCC-A-126023 | *Penicillium* | *corylophilum* |  | 1 |
| 60 | UBOCC-A-126024 | *Cadophora* | sp. |  | 1 |
| 61 | UBOCC-A-126025 | *Cladosporium* | *dominicanum* | 10, 26, 63, 66, 68, 179 | 7 |
| 62 | UBOCC-A-126026 | *Parengyodontium* | *album* | 163, 168 | 3 |
| 64 | UBOCC-A-126027 | *Penicillium* | *steckii* |  | 1 |
| 65 | UBOCC-A-126085 | *Wallemia* | *peruviensis* | 69, 70, 71, 72, 143, 144, 145, 147, 150, 151, 152, 153, 154, 156, 180 | 16 |
| 67 | UBOCC-A-126028 | *Ciliolarina* | sp. | 100, 120 | 3 |
| 81 | UBOCC-A-126029 | *Cladosporium* | *iranicum* |  | 1 |
| 84 | UBOCC-A-126030 | *Penicillium* | *chrysogenum* |  | 1 |
| 96 | UBOCC-A-226002 | *Hortaea* | *werneckii* | 91, 93, 94, 95, 123, 133, 135, 169 | 9 |
| 105 | UBOCC-A-126031 | *Penicillium* | *polonicum* |  | 1 |
| 106 | UBOCC-A-126032 | *Cladosporium* | *sphaerospermum* | 3, 9, 22, 29, 73, 74, 75, 76, 77, 79, 80, 82, 83, 88, 97, 99, 103, 108, 111, 113, 114, 115, 118, 119 | 25 |
| 110 | UBOCC-A-126033 | *Aspergillus* | *fumigatus* | 142, 155, 157 | 4 |
| 117 | UBOCC-A-126034 | *Phaeophlebiopsis* | *ravenelii* |  | 1 |
| 122 | UBOCC-A-126035 | *Cladosporium* | *pulvericola* | 86, 102, 121, 131, 132, 134, 136, 137, 141, 177 | 11 |
| 125 | UBOCC-A-126036 | *Cladosporium* | *halotolerans* | 85, 87, 90, 130, 127, 172, 175, 178 | 9 |
| 128 | UBOCC-A-126037 | *Preussia* | sp. |  | 1 |
| 129 | UBOCC-A-126038 | *Plectosphaerella* | *cucumerina* |  | 1 |
| 140 | UBOCC-A-126039 | *Penicillium* | *fellutanum* |  | 1 |
| 148 | UBOCC-A-126040 | *Neodevriesia* | sp. | 149 | 2 |
| 166 | UBOCC-A-126041 | *Neoascochyta* | *graminicola* |  | 1 |
| 167 | UBOCC-A-126042 | *Stemphylium* | *gracilariae* | 39, 45, 124, 126, 158, 159, 170 | 8 |
